# Metabolic and joint-loading benefits of a soft pneumatic hip exoskeleton across actuator placements: a musculoskeletal simulation study

**DOI:** 10.64898/2026.12.01.768263

**Authors:** Gunarajulu Renganathan, Elena M. Gutierrez-Farewik, Yuichi Kurita, Israel Luis

## Abstract

In soft exoskeletons, actuator placement determines the joint moment direction and interface force, yet is typically optimized for a single assistive goal. Using musculoskeletal simulation and bilevel optimization, we predicted the optimal stiffness, onset, and duration of a soft hip exoskeleton with pneumatic gel muscle actuators at three frontal-plane placements (medial, neutral, lateral) minimizing metabolic cost, hip contact force, or knee contact force, using walking data from five adults. Placements were compared at equal interface load and equal benefit across five assistance levels. Neutral placement yielded the largest metabolic cost reduction (12.5%), whereas lateral and neutral placements yielded similar hip contact force reductions (21.3% and 20.4%) and knee contact force reductions (4.7% and 4.4%). With lateral placement, the abduction moment lowered predicted gluteus medius force; medial placement raised it via an adduction moment. Minimizing metabolic cost achieved 76–81% of the achievable hip contact force reduction, whereas minimizing hip contact force achieved only 2–32% of the achievable metabolic cost reduction. At equal benefit, a 15% hip contact force reduction required 375 ± 94 N peak shear force with lateral placement versus 592 ± 131 N with neutral placement. Actuator placement sets the frontal-plane moment direction, which determines which muscles are offloaded and therefore which assistive goal is best served. Lateral placement is a promising design for joint offloading, but experimental validation of its predicted benefits and interface loads is needed.

## I. Introduction

**E**xoskeletons are designed to achieve specific assistive goals. Most have been designed and optimized to reduce the metabolic cost of walking [1], a relevant goal for long-distance walking and load-carrying, but other users have different needs. People with motor disorders, such as stroke or Parkinson’s disease, and older adults often walk more slowly and with greater effort, motivating assistance aimed at making walking easier and safer [2] – [4]. For people with joint degeneration, reducing joint loading is a primary objective: the knee adduction moment predicts radiographic progression of medial knee osteoarthritis [5], and the cumulative hip moment predicts progression [6]. Reducing joint contact forces is therefore an active area of research [7] – [9]. Joint loading also changes after neurological injury, such as stroke [10]. Assistance optimized for a single goal can alter gait mechanics in ways that increase metabolic cost [11] and frontal-plane hip torque also alters propulsion and stability [12]. Whether assistance designed for one goal also benefits other outcomes is important for real-world use, yet this relationship has rarely been quantified.

Assistive strategies that reduce joint contact forces have been explored mainly with rigid, motor-driven exoskeletons [13]. These devices are typically placed on the assisted limbs, yet their added mass might increase peak knee contact force [14], potentially offsetting part of the benefit of assistance. This motivates the use of lightweight solutions for reducing joint loading during movement. Among soft actuators, pneumatic gel muscles (PGMs) are promising because each weighs approximately 12 g, operates at low pressure, and has a high power-to-weight ratio [15]. They have been integrated into garments that assist the upper limb, ankle, and hip [16], [17]. Because a soft actuator lacks a rigid frame, however, its placement directly influences the force transmitted to the body [18] – [20].

Actuator placement influences both the potential benefits and the load on the user interface. The frontal-plane path of an actuator spanning the hip determines the direction of its assistive moment. A path that crosses the hip laterally incorporates an abduction component into the flexion moment, whereas a path that crosses it medially incorporates an adduction component. These different outcomes depend on different aspects of muscle function: hip flexors and abductors are major contributors to hip contact force during stance [21], whereas the vasti and gastrocnemius are major contributors to knee contact force [22]. Metabolic cost, in contrast, reflects energy consumption across the muscles. The direction of the assistive moment may therefore favor one assistive goal over another. At the same time, actuator force is transmitted to the wearer through the interface, where applied forces can limit user comfort [19], [23]. A placement that delivers the greatest benefit may therefore not do so at the lowest interface load, complicating the choice of placement.

Computer simulation allows investigation of how placement affects attained benefits and interface loads. Prior studies used simulation to determine how idealized assistance alters muscle dynamics and whole-body energetics [24], [25], and subsequent studies estimated ideal actuator forces from the structure of the muscle redundancy problem [26] or used bilevel optimization to predict the assistance that fulfills an explicit goal [11], [18], [27], [28], including multi-criteria formulations that weigh metabolic benefit against device power [29], [30]. However, effort-based simulations can overestimate the magnitude of optimal assistance [31], [32]. Comparing placements only at their respective optima may therefore obscure how their benefits trade off against interface load. Evaluating benefit and interface load across assistance levels instead allows placements to be compared at equal interface load or equal benefit, reflecting practical design constraints such as an interface load limit or a target benefit.

The aim of this study was to determine how actuator placement affects the benefits and interface load of a soft hip exoskeleton across different assistive goals (minimizing metabolic cost, hip contact force, and knee contact force). We hypothesized that the optimal actuator placement would differ across assistive goals because the frontal-plane direction of the assistive moment influences which muscles are offloaded and, consequently, the resulting biomechanical benefits. We further hypothesized that accounting for interface load would influence the relative ranking of actuator placements when comparing their performance.

## II Methods

We predicted the optimal assistance of a soft pneumatic hip exoskeleton using musculoskeletal simulation and bilevel optimization (Fig. 1(A-D)).

**Fig 1:**
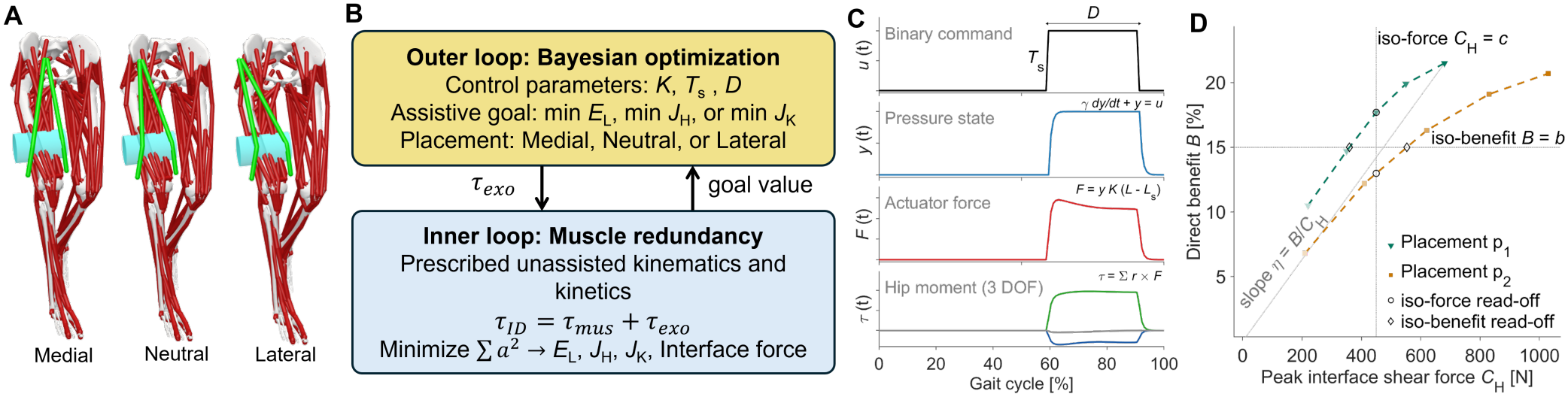
Overview of the simulation framework. (A) Musculoskeletal model with the three actuator placements (green): medial, neutral, and lateral. Each placement comprised two actuators routed from the pelvis to the lateral and medial sides of the distal thigh, and the placements differed in the frontal-plane position of the actuator path (6 cm spacing). (B) Actuation chain: a binary command *u*(*t*), active from the onset time *T*_*s*_ for the duration *D*, drives a first-order pressure state *y*(*t*); the pressure state, stiffness *K*, and actuator elongation (*L* − *L*_*s*_) set the actuator force *F* (*t*), and the actuator path sets the three-dimensional hip moment *τ* (*t*). (C) Bilevel optimization: the outer loop searches for *K, T*_*s*_, and *D* that minimize the assistive goal, and the inner loop solves the muscle redundancy problem under the prescribed unassisted kinematics and kinetics. (D) Comparison across assistance levels, illustrated with min *J*_*H*_ at two placements. Each placement traces a curve of direct benefit *B* against peak interface shear force *C*_*H*_ as the assistance level *λ* increases from 0 to 1. The iso-force read-off (circles) compares placements at equal interface load *c*, and the iso-benefit read-off (diamonds) compares the interface load that each placement requires for equal benefit *b*. The slope of the line from the origin to a point is the benefit-to-burden ratio *η*.

### A. Participants and Experimental Data

We used experimental data from five adults without movement disorder (2 males and 3 females; age 31.4 ± 7.4 years, height 1.75 ± 0.03 m, body mass 69.0 ± 10.3 kg; mean ± standard deviation) collected in a previous study [33]. Participants walked overground at their preferred speed (1.41 m/s, mean) at the Promobilia MoveAbility Lab, Stockholm, Sweden. Full-body marker trajectories and ground reaction forces had been recorded in that study, and we analyzed three gait cycles per participant. The original study was approved by the Swedish Ethical Review Authority (Dnr. 2020-02311), and all participants provided written informed consent, including consent to secondary use of the data.

### B. Musculoskeletal Models

We created a scaled musculoskeletal model for each participant from a static calibration trial using the generic model of Rajagopal et al. [34] in OpenSim [35]. We computed joint kinematics and kinetics for each gait cycle using OpenSim’s Inverse Kinematics and Inverse Dynamics tools. We calibrated musculotendon parameters for each participant using a two-stage optimization [33]: tendon stiffness, tendon slack length, and optimal fiber length obtained from previous ultrasonography measurements during walking [36], [37], and the parameters of the passive force–length relationships were adjusted to match passive joint moments measured with dynamometry [38]. These calibrated models were used in all simulations.

### C. Soft Exoskeleton Model

PGMs are soft actuators composed of a gel tube enclosed in a braided mesh [15], [17]. When the tube is pressurized, it expands radially, and the mesh converts this expansion into axial contraction, so the actuator generates tension along its length. In the exoskeleton, the actuators are sewn into a textile garment and supplied from a portable CO_2_ canister through a valve that is either open or closed [18]. We modeled each actuator as a massless, frictionless path actuator whose tension followed from a binary valve command, the actuator’s pressure dynamics, and its elongation (Fig. 1(B)).

The valve command was a binary signal *u*(*t*) that was active during a window defined by the onset time *T*_*s*_ and the duration *D*, both expressed as a percentage of the gait cycle:

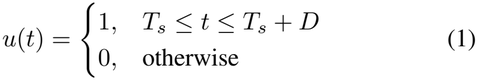

The pressure response of the actuator to the command was represented by a first-order system identified from the experimental characterization of the actuator [18]:

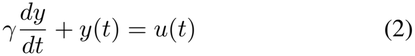

where *y* (*t*) *∈* [0, 1] is the normalized pressure state, and *γ* is the time constant that captures the actuator’s inflation and deflation delay. We integrated Equation (2) over the gait cycle for each candidate command. The tension of actuator *i* was proportional to the pressure state, the actuator stiffness *K*, and the actuator elongation:

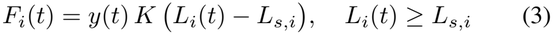

where *L*_*i*_ is the length of actuator *i* along its path (m), computed from the model kinematics; *L*_*s,i*_ is its slack length (m), and *K* is the effective stiffness of one actuator (N/m), so that *K* (*L*_*i*_ − *L*_*s,i*_) is a force (N). Each actuator is a bundle of two PGMs arranged in parallel, which share the same supply pressure but double the effective stiffness per unit pressure relative to a single PGM: with *β*_1_ = 5 N *·* m^−1^ *·* kPa^−1^ for one PGM [18], the bundle has *β* = 2*β*_1_ = 10 N *·* m^−1^ *·* kPa^−1^, so *K* = *βP*. For example, at a supply pressure of 100 kPa, the bundle has *K* = 1000 N*/*m. The optimizer explored *K* between 500 and 3000 N/m, corresponding to an equivalent supply pressure of 50–300 kPa for the bundle (Additional file 1: Fig. S7).

The assistive moment of each degree of freedom *k* of the hip (flexion–extension, abduction–adduction, and internal–external rotation) was the sum of the contributions of the two actuators of a placement (pair of actuators A and B), *i ∈ {A, B}*:

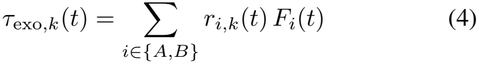

where *r* _*i,k*_ is the moment arm of actuator *i* about degree of freedom *k*. Because the actuator path is not aligned with a single anatomical axis, the assistive moment has components in all three planes, and the path’s frontal-plane position determines their relative magnitudes.

We simulated three placements of the actuator pair (medial, neutral, and lateral), displaced in the frontal plane in steps of 6 cm (Fig. 1(A)). These placements lie within the feasible space of textile-integrated devices, and anchor-point variations of this magnitude alter the biomechanics and energetics of exosuit-assisted walking [20]. Both actuators shared the same stiffness, onset time, and duration, because independent control of paired PGMs yielded only marginal gains over coupled control in prior work [18]. Each assistive profile was therefore defined by three control parameters, *K, T*_*s*_, and *D*, bounded by 500 *≤ K ≤* 3000 N*/*m, 30 *≤ T*_*s*_ *≤* 70% of the gait cycle, 5 *≤ D ≤* 50% of the gait cycle, and *T*_*s*_ + *D ≤* 100% of the gait cycle.

### D. Bilevel Optimization

We predicted optimal assistance with a bilevel optimization [11], [18]. This approach nests one optimization within another (Fig. 1(C)). The inner loop solved the muscle redundancy problem using the formulation of De Groote et al. [39], reimplemented with direct collocation in CasADi (Opti), and solved with IPOPT (MUMPS linear solver, tolerance 10^−6^, maximum 1000 iterations, exact second derivatives, gradient-based scaling) on a 100 Hz mesh. Muscle controls were computed by minimizing the sum of squared muscle activations, subject to activation and contraction dynamics.

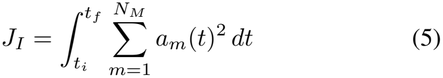

where *a*_*m*_ is the muscle activation of muscle *m, t*_*i*_ and *t*_*f*_ are the initial and final times of the gait cycle, and *N*_*M*_ is the total number of muscles in the musculoskeletal model, respectively. Joint kinematics and kinetics were prescribed from the unassisted gait cycle, so that at each degree of freedom *k* the net joint moment from inverse dynamics was reproduced by the sum of the muscle moments and the assistive moment:

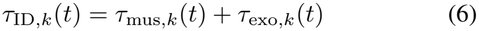

The outer loop searched for control parameters that minimized the assistive goal, which was computed from the inner-loop solution. Because each outer-loop evaluation required an inner-loop solution, we used Bayesian optimization (bayesopt, Statistics and Machine Learning Toolbox, MATLAB R2024a) with a budget of 100 evaluations, parallelized over six workers; inner-loop simulations used OpenSim 4.5 [35]. We performed one bilevel optimization for each participant, gait cycle, placement, and goal (5*×*3*×*3*×*3 = 135 optimizations). Parameter bounds are provided in Additional file 1.

### E. Assistive Goals

We defined three assistive goals: minimizing the assisted leg’s muscle metabolic cost (min *E*_*L*_), the hip contact force (min *J*_*H*_), and the knee contact force (min *J*_*K*_). Metabolic cost was computed from the muscle states (inner loop) with the model of Bhargava et al. [40], as modified in Luis et al. [33], and averaged over the gait cycle:

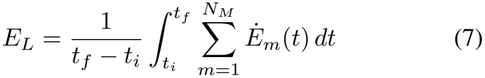

where *t*_*i*_ and *t*_*f*_ are the initial and final times of the gait cycle, *N*_*M*_ is the number of leg muscles, and *Ė*_*m*_ is the metabolic power of muscle *m*, which we constrained to be non-negative [25] and to account for positive muscle mechanical power [41]. Joint contact forces were computed with the joint reaction analysis of OpenSim [42] and averaged over the stance phase:

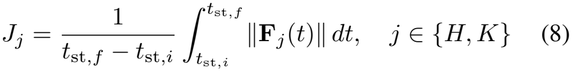

where **F**_*j*_ is the contact force vector at joint *j*, expressed in the distal segment, and *t*_st,*i*_ and *t*_st,*f*_ are the initial and final times of stance. Contact forces were normalized to body weight (BW). The contact force computation is available at https://github.com/gunarajulu/Multi-Criteria_Exo.

### F. Assistance Levels

Effort-based simulations can overestimate the magnitude of optimal assistance [31], [32], so we evaluated each optimal profile across a range of assistance levels rather than only at the optimal solution. For each participant, gait cycle, placement, and goal, the bilevel optimization returned an optimal stiffness (*K*^*∗*^) together with an optimal onset time (*T*_*s*_) and duration (*D*). Because re-optimizing timing at every assistance level would conflate the effect of assistance magnitude with the effect of timing, we held the optimal timing fixed and swept stiffness in equal steps from the actuator’s lower bound to its optimal value:

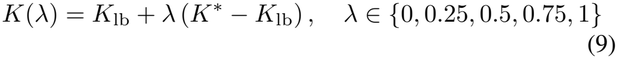

where *K*_lb_ = 500 N*/*m is the lower bound of the stiffness. The level *λ* = 0 corresponds to the least assistance that the actuator can deliver with the optimal timing (*K* = *K*_lb_), and *λ* = 1 to the optimal solution (*K* = *K*^*∗*^); in the figures, these levels are labeled L.Bound and Bilevel (Fig. 2a). Each level was simulated with the inner loop, yielding 3 placements *×*3 goals *×*5 levels = 45 configurations per participant and gait cycle.

**Fig 2:**
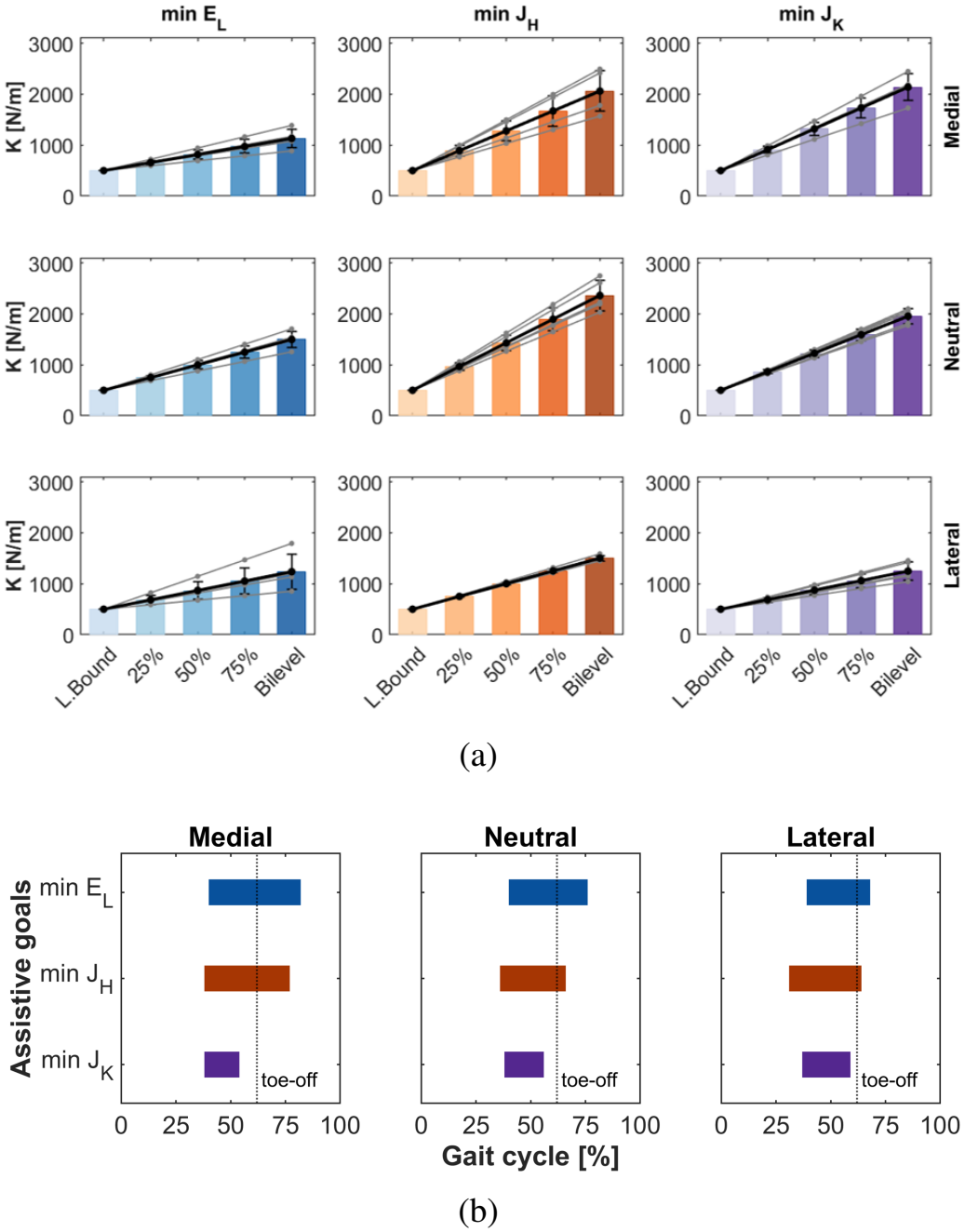
Optimal control parameters. (a) Stiffness *K* at the five assistance levels for each assistive goal (columns) and placement (rows). L.Bound corresponds to *λ* = 0 (stiffness lower bound, 500 N/m) and Bilevel to *λ* = 1 (optimal solution); intermediate levels were obtained by linear scaling (Equation (9)). Bars show means, error bars ± 1 standard deviation, and gray lines show individual participants. (b) Optimal onset time *T*_*s*_ and duration *D*, shown as the active window over the gait cycle for each goal and placement; the dotted line marks toe-off. min *E*_*L*_, min *J*_*H*_ , and min *J*_*K*_: goals of minimizing metabolic cost, hip contact force, and knee contact force.

### G. Interface Load

The interface loads were the actuator forces applied to the human segments. We analyzed only the thigh interface. We modeled the thigh volume as a cylinder (radius 5 cm, length 17 cm, centered 25 cm distal to the hip joint center, axis along the thigh), and the actuator path passed in front of it. We decomposed actuator force at the thigh interface into normal (perpendicular to the thigh surface) and shear (tangential to it) components and computed the peak of each component over the gait cycle. We used the peak interface shear force, *C*_*H*_ , as the comfort metric because shear was the dominant interface load component and limits user comfort [23], [43], [44]. For completeness, we also reported peak normal force and peak total force.

Because optimal solutions of this actuator can require interface forces near or above reported thigh comfort limits [19], [23], we also evaluated benefit and interface load at submaximal assistance levels.

### H. Data Analysis

Outcomes were averaged across gait cycles for each participant, and the optimal control parameters reported (*K, T*_*s*_, and *D*) are participant means of the per-cycle optima. We analyzed the simulations in five steps: direct and indirect benefits, co-benefit ratios, muscle-level mechanisms, the benefit-to-burden ratio, and comparisons at equal interface load and equal benefit.

### Direct and indirect benefits

For each configuration, the change in each outcome *G ∈ {E*_*L*_, *J*_*H*_, *J*_*K*_*}* was computed relative to unassisted walking:

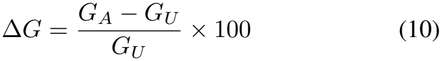

where *G*_*A*_ and *G*_*U*_ are the outcomes with and without assistance. The reduction in the outcome targeted by the goal, *B* = −Δ*G*, is the direct benefit, and the changes in the two non-targeted outcomes are the indirect benefits. Arranging the three goals against the three outcomes gives a goal-by-outcome matrix for each placement and assistance level, in which the diagonal holds the direct benefits and the off-diagonal entries hold the indirect benefits.

### Co-benefit ratio

To quantify how much of an outcome’s achievable reduction is obtained without targeting it, we defined the co-benefit ratio of goal *T* on outcome *Y*. It is the reduction in *Y* under min *T* divided by the reduction in *Y* under min *Y*, at the same placement and at the optimal solution:

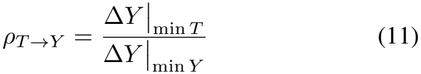

A ratio close to one means that goal *T* delivers most of the achievable reduction in *Y*. A ratio close to zero means that reducing *Y* requires its own goal. A negative ratio means that goal *T* increases *Y*.

### Muscle-level mechanisms

To explain the effects of placement, we examined the three components of the optimal assistive moment and the forces of the muscles that contribute most to hip and knee contact forces [21], [22]: gluteus medius, psoas, rectus femoris, vastus lateralis, biceps femoris long and short heads, and gastrocnemius medialis.

### Benefit-to-burden ratio

Each placement and goal was characterized by five points in the plane of direct benefit *B* against peak interface shear force *C*_*H*_ , one per assistance level (Fig. 1(D)). The benefit-to-burden ratio quantified the direct benefit delivered per unit of interface load at each level:

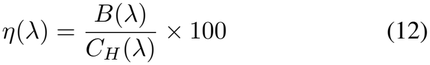

expressed in percentage points of benefit per 100 N of peak interface shear force. Geometrically, *η* is the slope of the line from the origin to each level’s point (Fig. 1(D)).

### Iso-force and iso-benefit comparisons

Because the same assistance level corresponds to different interface loads at different placements, a second-order polynomial regression was fitted to the five data points for each participant, placement, objective function, and outcome to characterize the relationship between benefit and peak interface shear force. Placements were compared among these fitted curves rather than at matched assistance levels. Two read-offs were obtained from each participant-specific fitted curve (Fig. 1(D)). The iso-force read-off, *B*_*p*_(*c*), represents the benefit that placement *p* delivers at a prescribed interface load *c*; it identifies the placement that delivers the largest benefit when the interface load is limited. The iso-benefit read-off, *C*_*p*_(*b*), is the interface load that placement *p* requires to deliver a prescribed benefit *b*; it identifies the placement that delivers a required benefit at the lowest interface load.

Both read-offs were restricted to the force and benefit ranges spanned by the participant-specific fitted curve. Above the interface load of the optimal solution, a placement was assigned its bilevel benefit, and a benefit outside a curve’s range was reported as not attained rather than extrapolated. Because each read-off is a point on an assistance curve, it also gives the indirect benefits delivered at that point; both read-offs are therefore shown in the goal-by-outcome matrix of Fig. 3(D)Fig. 3. Read-offs were computed from each participant’s curves at interface loads of 300, 400, and 500 N and at direct benefits attained by at least two placements (Additional file 1: Table S1). Participant-level read-offs were then summarized across participants. For reference, the coefficients and coefficients of determination (*R*^2^) of the same polynomial fitted to the group-mean curves are provided in Additional file 1: Table S2.

**Fig 3:**
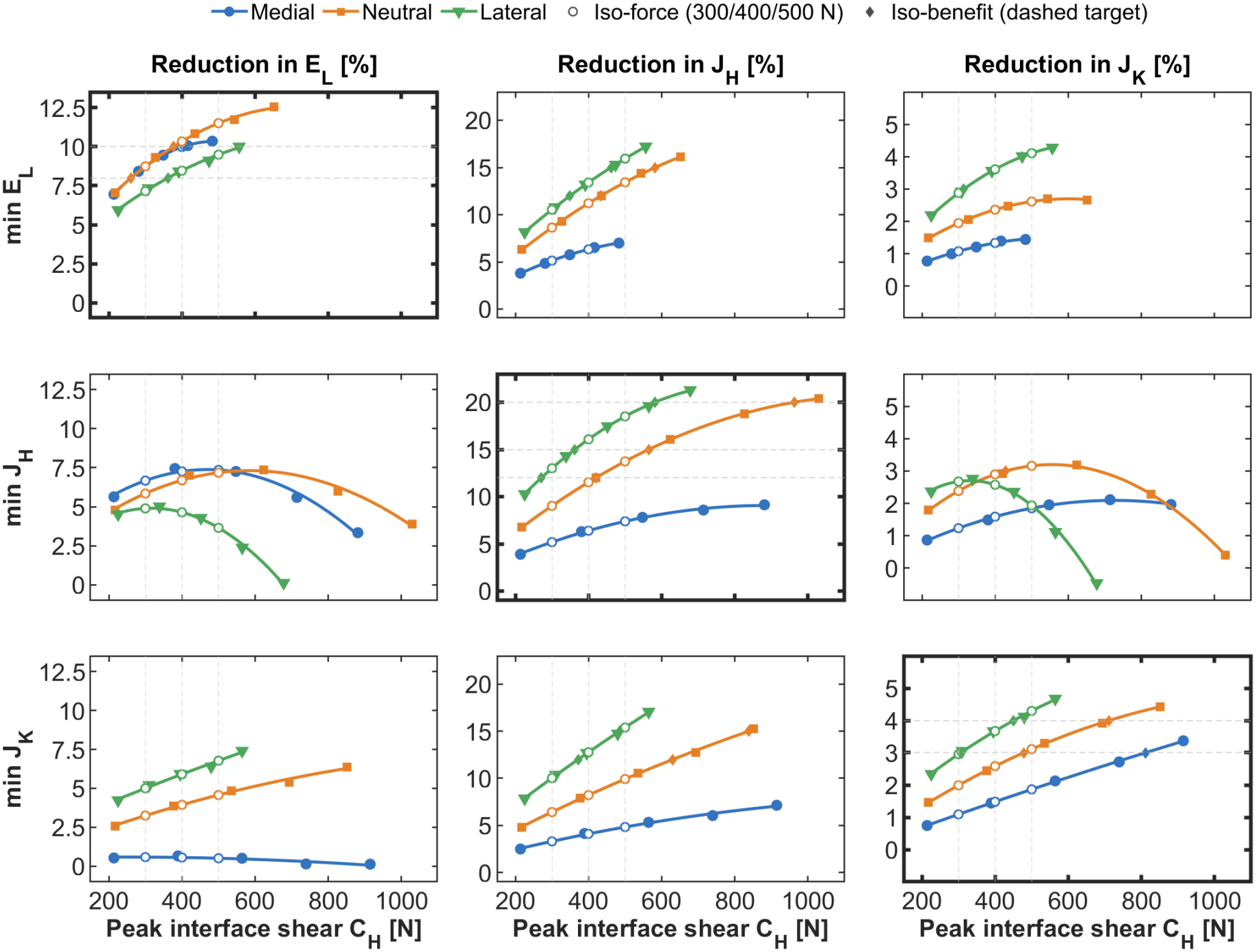
Direct and indirect benefits against interface load, with iso-force and iso-benefit read-offs. Goal-by-outcome matrix: rows correspond to the assistive goal (min *E*_*L*_, min *J*_*H*_ , min *J*_*K*_) and columns to the outcome, with one vertical scale per column so that goals can be compared on the same outcome. Each line connects the five assistance levels of one placement (*λ* = 0 to 1, from left to right) against peak interface shear force *C*_*H*_ . Framed panels show direct benefits, and the other panels show indirect benefits; positive values are reductions (−Δ*G*, Equation (10), and values below zero indicate that the outcome increased. Open circles mark the iso-force read-offs at 300, 400, and 500 N (dotted vertical lines). Filled diamonds mark the iso-benefit read-offs at the prescribed direct benefits (dashed horizontal lines in the framed panels) and, in the other panels of the same row, the indirect benefits delivered at that point.

### Summary statistics

Outcomes are reported as means ± standard deviations across the five participants, and individual participant values are shown in the figures. Given the small cohort, we did not perform inferential statistics and interpreted differences between placements relative to the standard deviation across participants. For the iso-force and iso-benefit read-offs, means and standard deviations were computed over the participants whose curves reached the prescribed force or benefit, and the number of participants *n* is given in square brackets when fewer than five reached it (Additional file 1: Table S1).

## III. Results

### A. Optimal Assistance Depended on the Assistive Goal and Placement

The optimal stiffness (*K*^*∗*^) and timing (*T*_*s*_, *D*) depended on both the assistive goal and the placement (Fig. 2). At medial and neutral placements, min *J*_*H*_ and min *J*_*K*_ had higher optimal stiffness than min *E*_*L*_ (medial: 2101 versus 1132 N/m; neutral: 2159 versus 1498 N/m). At lateral placement, stiffness was similar across goals, averaging 1330 N/m (Fig. 2a). Assistance onset occurred between 31% and 40% of the gait cycle, while duration varied with goal and placement (Fig. 2b). min *J*_*K*_ consistently produced the shortest assistance duration (16–22% of the gait cycle), ending before toe-off, whereas min *E*_*L*_ and min *J*_*H*_ extended beyond toe-off. For min *E*_*L*_, duration decreased from 42% of the gait cycle at medial placement to 29% at lateral placement.

### B. At the Optimal Solution, Placement Mattered Most for Hip Contact Force

Table. I and Fig. 3 give the goal-by-outcome matrix: the diagonal entries are the direct benefits, and the off-diagonal entries are the indirect benefits. At the optimal solution, most differences in direct benefit between placements were smaller than the differences between participants. The exception was hip contact force, for which medial placement reduced by less than half as much as the other placements (Fig. 3, Table 1). Neutral placement yielded the largest metabolic cost reduction (12.5 ± 2.5%), whereas medial and lateral placements gave similar reductions (10.3 ± 2.9% and 10.0 ±1.9%). Lateral placement yielded the largest reduction in hip contact force (21.3 ± 2.5%), nearly the same as neutral placement (20.4 ± 3.5%), whereas medial placement reduced it by less than half as much (9.2 ± 2.1%). Knee contact force reductions were small in all configurations, with lateral (4.7±1.3%) and neutral (4.4 ± 1.2%) placements slightly exceeding medial placement (3.4 ± 1.1%). For every goal and placement, direct benefits increased monotonically with assistance level, from 0.7–10.4% at *λ* = 0 to 3.4–21.3% at *λ* = 1 (Fig. 3; individual participants and time series in Additional file 1: Figs. S1–S6).

**TABLE 1:** Outcomes at the optimal solution (*λ* = 1) for each placement and assistive goal. Δ*E*_*L*_, Δ*J*_*H*_ , and Δ*J*_*K*_ are the changes in metabolic cost, hip contact force, and knee contact force relative to unassisted walking (negative values are reductions), and bold values are direct benefits. *K*^*∗*^ is the optimal stiffness and *C*_*H*_ the peak interface shear force. Values are means (standard deviations) across five participants.

| Placement | Goal | Δ*E<sub>L</sub>* [%] | Δ*J<sub>H</sub>* [%] | Δ*J<sub>K</sub>* [%] | *K*<sup>\*</sup> [N/m] | *C<sub>H</sub>* [N] |
|---|---|---|---|---|---|---|
| Medial | min *E<sub>L</sub>* | **−10.3 (2.9)** | −7.0 (1.4) | −1.4 (0.6) | 1132 (180) | 483 (68) |
|  | min *J<sub>H</sub>* | −3.3 (5.2) | **−9.2 (2.1)** | −2.0 (1.3) | 2061 (399) | 881 (162) |
|  | min *J<sub>K</sub>* | −0.2 (1.1) | −7.3 (2.1) | **−3.4 (1.1)** | 2140 (259) | 914 (93) |
| Neutral | min *E<sub>L</sub>* | **−12.5 (2.5)** | −16.1 (2.6) | −2.7 (0.9) | 1498 (161) | 652 (62) |
|  | min *J<sub>H</sub>* | −3.8 (1.6) | **−20.4 (3.5)** | −0.4 (1.5) | 2362 (302) | 1029 (120) |
|  | min *J<sub>K</sub>* | −6.4 (2.5) | −15.3 (3.0) | **−4.4 (1.2)** | 1955 (151) | 852 (57) |
| Lateral | min *E<sub>L</sub>* | **−10.0 (1.9)** | −17.2 (3.1) | −4.3 (1.9) | 1237 (342) | 556 (147) |
|  | min *J<sub>H</sub>* | −0.2 (2.7) | **−21.3 (2.5)** | +0.5 (1.3) | 1503 (51) | 678 (26) |
|  | min *J<sub>K</sub>* | −7.4 (2.4) | −17.2 (1.6) | **−4.7 (1.3)** | 1249 (180) | 564 (90) |

### C. Indirect Benefits were Asymmetric Across Assistive Goals and Depended on Placement

Minimizing metabolic cost delivered most of the achievable hip offloading, whereas minimizing hip contact force delivered little of the achievable metabolic reduction (Fig. 3, Table. I). At the optimal solution, the co-benefit ratio of min *E*_*L*_ on hip contact force was 0.76, 0.79, and 0.81 at medial, neutral, and lateral placement, and that of min *J*_*K*_ was 0.79, 0.75, and 0.81. In contrast, the co-benefit ratio of min *J*_*H*_ on metabolic cost was only 0.32, 0.30, and 0.02. At lateral placement, min *E*_*L*_ also delivered approximately 90% of the achievable knee contact force reduction, and min *J*_*K*_ approximately 74% of the achievable metabolic reduction, whereas min *J*_*H*_ slightly increased knee contact force (ratio of approximately −0.1). The asymmetry for min *J*_*H*_ was only present at high assistance levels: under min *J*_*H*_ , the metabolic cost reduction peaked at intermediate levels (*∼*5–7% at *λ* = 0.25–0.5) and decreased to 0.2–3.8% at the optimal solution (Fig. 3). Hip offloading was thus largely a by-product of min *E*_*L*_, whereas metabolic cost reduction was not a by-product of min *J*_*H*_.

Placement determined which indirect benefits accompanied each assistive goal. Under min *E*_*L*_, lateral placement produced a metabolic reduction similar to medial placement (10.0% and 10.3%) and lower than neutral placement (12.5%), yet the largest hip (17.2%) and knee (4.3%) contact force reductions (neutral: 16.1% and 2.7%; medial: 7.0% and 1.4%; Table 1), at a lower peak shear force than neutral placement (556±147 N versus 652±62 N). Under min *J*_*K*_, lateral placement reduced all three outcomes (metabolic cost 7.4%, hip contact force 17.2%, knee contact force 4.7%), exceeding neutral placement under the same goal on each (6.4%, 15.3%, and 4.4%). Under min *J*_*H*_ , the indirect benefits were smaller, and knee contact force increased slightly at lateral placement (+0.5%).

### D. Placement Changed the Frontal-Plane Moment and the Muscle Forces that Load the Hip and Knee

At medial and neutral placements, the assistive moment was dominated by hip flexion, whereas at lateral placement the abduction moment was as large as the flexion moment (Fig. 4). Under min *E*_*L*_ and min *J*_*H*_ , flexion moments were applied from late stance into early swing and were largest at neutral placement (peaks of *∼*40 and 48 N*·*m), followed by medial (30 and 44 N*·*m) and lateral placement (25 and 32 N*·*m); under min *J*_*K*_, they ended before toe-off. In the frontal plane, the moment changed direction with placement: lateral placement produced an abduction moment during late stance (peak of *∼*30–38 N*·*m across assistive goals), medial placement an adduction moment (15–28 N*·*m), and neutral placement a small abduction moment (11–19 N*·*m). Moments about the longitudinal axis remained below 7 N*·*m. The frontal-plane component was therefore the clearest difference between placements.

**Fig 4:**
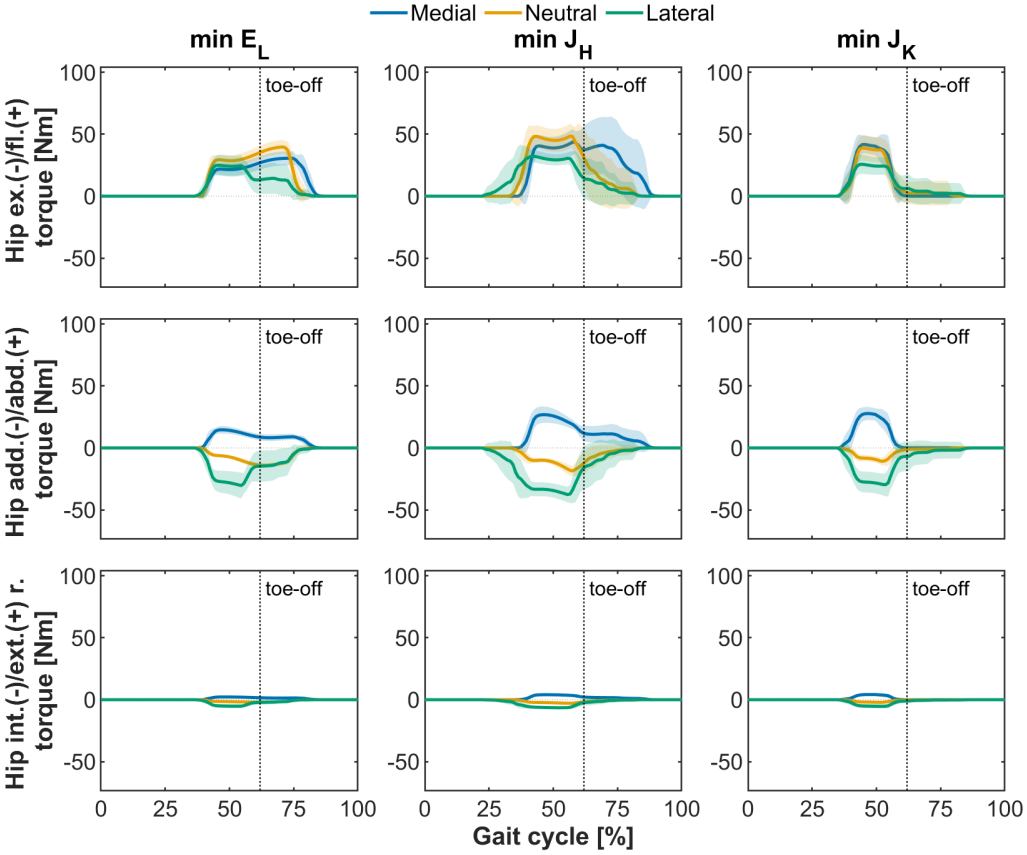
Optimal assistive moment of the hip at the optimal solution for each assistive goal (columns) and placement (colors): flexion–extension (top), abduction–adduction (middle), and internal–external rotation (bottom). Lines show means and shaded areas±1 standard deviation across participants; the dotted line marks toe-off. Negative abduction–adduction values denote abduction.

The direction of the frontal-plane moment determined whether gluteus medius was offloaded or loaded under every goal (Fig.S8, S9). During late stance, lateral placement reduced the peak of gluteus medius force from *∼*460 N to 230 N, neutral placement reduced it only slightly (*∼*400 N), and medial placement increased it to *∼*540, 680, and 700 N under min *E*_*L*_, min *J*_*H*_ , and min *J*_*K*_. All placements reduced psoas force from a late-stance peak of *∼*780 N. The reductions were largest at neutral placement (to *∼*170–240 N across goals) and smallest at medial placement under min *E*_*L*_ (*∼*530 N). Because gluteus medius and hip flexors are the largest contributors to hip contact force during stance [21], these muscle changes are consistent with the differences in hip contact force reduction between placements (Table. I). Lateral placement offloaded both contributors, whereas neutral placement primarily reduced the hip flexor contribution. Despite these differences, both placements achieved similar reductions. Medial placement reduced the hip flexor contribution but increased the contribution from the hip abductors, resulting in a smaller overall reduction.

Knee contact force responded weakly to every goal (at most 4.7%), but for different reasons (Fig. S8). Under min *E*_*L*_ and min *J*_*H*_ , the lower rectus femoris force was compensated by higher vasti force, which offset the knee benefit entirely at lateral placement under min *J*_*H*_ (+0.5%; Table. I). Under min *J*_*K*_, rectus femoris and vasti forces were largely preserved, but gastrocnemius medialis, the largest late-stance contributor to knee contact force [22], decreased only modestly (from *∼*850 N to 680–780 N). Even when the optimizer targeted knee contact force, the reduction stayed below 5% because hip assistance changed the force of the muscles that load the knee only slightly.

### E. Interface Load Scaled with Stiffness and Differed Between Placements

Peak interface shear force increased with stiffness at every placement, from *∼*200 N at *λ* = 0 to 483–1029 N at *λ* = 1 (Table. II, Fig. 3); the lower end of that range corresponded to medial placement under min *E*_*L*_ and the upper end to neutral placement under min *J*_*H*_ . Across placements and goals, peak shear force was proportional to stiffness (ratio of 0.43–0.45 N per N/m), so that interface load and stiffness ordered the configurations identically. Because this ratio differed little between placements, comparisons at equal interface load were nearly equivalent to comparisons at equal stiffness, and thus at equal supply pressure. At the optimal solution, lateral placement produced the lowest peak shear force under min *J*_*H*_ and min *J*_*K*_ (678±26 N and 564±90 N, respectively), and medial placement produced the lowest under min *E*_*L*_ (483±68 N). Lateral placement also produced the lowest shear-to-normal ratio (5.7–5.8, compared with 8.9–9.0 at medial and 11.1–11.8 at neutral placement) and peak normal forces of 95–118 N, among the highest of all configurations.

**TABLE 2:** Peak human–device interface loads at the optimal solution for each placement and assistive goal. Values are means (standard deviations) across five participants. Peak total, shear, and normal forces are in newtons; the shear-to-normal ratio is dimensionless.

| Placement | Goal | Peak total force [N] | Peak shear force [N] | Peak normal force [N] | Shear-to-normal ratio (SNR) |
|---|---|---|---|---|---|
| Medial | min *E<sub>L</sub>* | 487 (68) | 483 (68) | 57 (16) | 8.9 (1.3) |
|  | min *J<sub>H</sub>* | 885 (162) | 881 (162) | 103 (28) | 8.9 (1.6) |
|  | min *J<sub>K</sub>* | 918 (93) | 914 (93) | 104 (24) | 9.0 (1.4) |
| Neutral | min *E<sub>L</sub>* | 654 (62) | 652 (62) | 56 (10) | 11.8 (0.8) |
|  | min *J<sub>H</sub>* | 1032 (120) | 1029 (120) | 93 (19) | 11.1 (0.8) |
|  | min *J<sub>K</sub>* | 852 (57) | 852 (57) | 72 (19) | 11.7 (0.9) |
| Lateral | min *E<sub>L</sub>* | 564 (147) | 556 (147) | 95 (31) | 5.8 (0.2) |
|  | min *J<sub>H</sub>* | 688 (26) | 678 (26) | 118 (20) | 5.7 (0.2) |
|  | min *J<sub>K</sub>* | 574 (90) | 564 (90) | 98 (32) | 5.8 (0.2) |

### F. Benefit-to-Burden Ratio Decreased with Assistance Level

The benefit-to-burden ratio decreased with assistance level in eight of the nine goal–placement combinations (Fig. 3; values in Additional file 1: Table S3). Between *λ* = 0 and *λ* = 1, it decreased under min *E*_*L*_ from 3.3 to 2.1 percentage points per 100 N at medial, from 3.2 to 1.9 at neutral, and from 2.6 to 1.8 at lateral placement, and under min *J*_*H*_ from 1.8 to 1.0 at medial, from 3.1 to 2.0 at neutral, and from 4.6 to 3.1 at lateral placement. Under min *J*_*K*_, it decreased from 0.7 to 0.5 at neutral and from 1.0 to 0.8 at lateral placement, and remained very low at medial placement (0.35–0.37 across all levels). The last increment of assistance was the least efficient. At lateral placement under min *J*_*H*_ , increasing *λ* from 0.75 to 1 added only 1.6 percentage points of hip contact force reduction but 113 N of peak shear force; over the same step, the metabolic reduction decreased from 2.4% to 0.2%, and knee contact force changed from a 1.1% reduction to a 0.5% increase. At *λ* = 0.75, lateral placement under min *J*_*H*_ already delivered 92% of the hip contact force reduction obtained at the optimal solution (*λ* = 1) with 83% of its peak shear force. When placements were ranked by the benefit-to-burden ratio at matched assistance levels, medial placement marginally exceeded neutral placement under min *E*_*L*_ at every level (e.g., 2.11 versus 1.92 at *λ* = 1), the reverse of the ranking by benefit alone (standard deviations overlapped at low levels). Because the same level corresponds to different interface loads at different placements, we next compared placements at equal interface load and at equal benefit.

### G. Comparisons at Equal Interface Load and Equal Benefit Refined the Choice of Placement

At equal interface load, lateral placement delivered the largest reductions in hip and knee contact force across the range of interface loads tested (Fig. 3, open circles; Additional file 1: Table S1). At 400 N, lateral placement reduced hip contact force by 16.1 ± 2.3% under min *J*_*H*_ , compared with 11.5 ± 1.3% at neutral and 6.4 ± 0.9% at medial placement, and reduced knee contact force by 3.7 ± 1.0% under min *J*_*K*_, compared with 2.6±0.9% and 1.5±0.5%. The same read-off showed the cost of min *J*_*H*_ on the other outcomes: at 400 N under min *J*_*H*_ , lateral placement retained a metabolic reduction of *∼*4.6%, compared with *∼*6.8% at neutral and *∼*7.5% at medial placement. Read at equal benefit, lateral placement required less interface load than neutral placement. All five participants reached a 15% hip contact force reduction with both placements: 375 ± 94 N with lateral placement and 592±131 N with neutral placement; medial placement did not reach it in any participant. A 20% reduction was reached by 4 of 5 participants with lateral placement (527 ± 48 N) and by 2 of 5 with neutral placement (815 ± 101 N). Similarly, a 3% knee contact force reduction under min *J*_*K*_ required 343 ± 152 N with lateral placement, compared with 439 ± 132 N with neutral placement (4 of 5 participants) and 677 ± 17 N with medial placement (3 of 5 participants). Under min *J*_*H*_ and min *J*_*K*_, accounting for interface shear force therefore preserved the ranking obtained from the direct benefit alone, but it separated lateral from neutral placement more clearly: at 400 N, the hip reduction differed by 4.6 percentage points (16.1% versus 11.5%), compared with 0.9 percentage points at the optimal solution (21.3% versus 20.4%).

**Fig 5:**
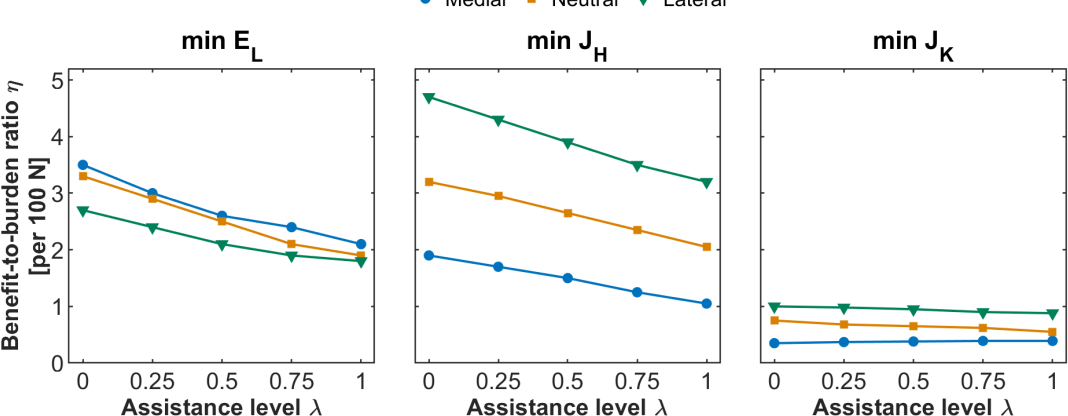
Benefit-to-burden ratio *η* (percentage points of direct benefit per 100 N of peak interface shear force) at the five assistance levels for each assistive goal and placement. The ratio is the slope of the line from the origin to each point in the framed panels of Fig. 3. Values are means across five participants

Under min *E*_*L*_, the two read-offs qualified the conclusion drawn from the direct benefit alone. At equal interface load, medial and neutral placements delivered similar metabolic reductions at 300 N (8.7 ± 1.6% and 8.7 ± 1.3%) and 400 N (9.8 ± 2.2% and 10.3 ± 1.7%), whereas lateral placement delivered less (7.1 ± 1.0% and 8.3 ± 1.1%). Above 483 N, the force at which medial placement reaches its optimal solution, only neutral placement delivered larger metabolic reductions, reaching 12.5% at 652 ± 62 N (Table. I). At equal benefit, medial and neutral placements required similar interface loads for an 8% reduction (268 ± 33 N [3 of 5 participants] and 298 ± 94 N [4 of 5]) and a 10% reduction (349 ± 79 N [3 of 5] and 349 ± 53 N [4 of 5]), whereas lateral placement required more (349 ± 71 N [4 of 5] and 505 ± 94 N [3 of 5]). At these points, however, lateral placement also delivered the largest reductions in hip and knee contact force (Fig. 3). Medial and neutral placements therefore delivered similar metabolic reductions at moderate interface loads; neutral placement was preferable when metabolic reductions beyond 10% were required, and lateral placement was preferable when min *E*_*L*_ was also expected to offload the joints.

## IV Discussion

In this study, we examined how actuator placement and assistive goal jointly determine the benefit of a soft hip exoskeleton and the interface load at which that benefit is delivered. The results were consistent with our hypothesis: the best placement depended on the assistive goal. Neutral placement produced the largest metabolic reduction (12.5% versus 10.0% at lateral placement), and lateral placement produced the largest hip and knee contact force reductions, particularly at equal interface load. The frontal-plane direction of the assistive moment accounted for this dependence in the simulations, because it determined whether the hip abductors were offloaded or loaded. Accounting for interface shear force preserved the ranking for joint offloading but separated placements more clearly; for metabolic cost, it made medial and neutral indistinguishable up to 400 N. The benefit-to-burden ratio decreased with assistance level in all but one configuration (medial min *J*_*K*_, where it was flat).

### Placement Determines which Assistive Goal a Soft Hip Actuator Serves

The dependence of the best placement on the assistive goal follows from the muscles on which each outcome depends. Hip contact force during stance is dominated by the hip abductors and flexors [21], so an actuator that assists both hip flexion and abduction offloads both contributors. Lateral placement did so, reducing both psoas and gluteus medius forces (Fig. S8). Medial placement offloaded the hip flexors, but its adduction moment increased the force that the abductors had to generate. Neutral placement mostly delivered force during flexion and, under min *E*_*L*_, produced the largest flexion moment (Fig. 4), which may explain its greater metabolic reduction. This mechanism is consistent with experimental evidence that anchor-point position alters the energetics and biomechanics of exosuit-assisted walking [20]. Experimental studies reported reduced metabolic cost with hip abduction assistance [45], and improved propulsion and stability with combined frontal and sagittal hip torque after stroke [12], but neither measured joint loading. Our predictions suggest that the frontal-plane component may act on joint loading at least as much as on metabolic cost, an effect that metabolic measurements alone would not detect. Because the actuator path, rather than its control, sets this component, it is a design choice that should be matched to the assistive goal before fabrication.

### Choosing a Placement also Chooses a Set of Indirect Benefits

The goal determined the direction of the trade-off, and the placement determined its magnitude. Minimizing metabolic cost also reduced hip contact force, likely because both are met by reducing hip flexor force (Fig. S8), whereas maximizing hip offloading reduced the metabolic savings and, at lateral placement, slightly increased knee contact force (+0.5%). Under min *E*_*L*_ and min *J*_*K*_, the abduction moment of the lateral placement additionally offloaded gluteus medius, yielding larger hip force reductions than neutral placement. For users who need both benefits, such as older adults with hip osteoarthritis, in whom cumulative hip loading predicts disease progression [6], or people after stroke, who walk with greater effort [2], [3] and show altered joint loading [10], a lateral actuator optimized for metabolic cost may be a reasonable candidate design to test. It retained 10.0% metabolic reduction together with 17.2% hip contact force reduction, although a 10% metabolic reduction required more interface force than at neutral placement (505 ± 94 N versus 349 ± 53 N, reached by 3 and 4 of 5 participants, respectively). Neutral placement remains preferable when metabolic reductions above about 10% are required. Testing these recommendations will require measuring metabolic cost, hip loading, and thigh interface force together in a prototype worn by these populations. These predictions for adults without disability could serve as a reference for future simulations that model the altered neuromuscular control of these populations.

The limited knee benefit likely reflects the reach of a hip-spanning actuator rather than a limitation of the optimization. With the net knee moment prescribed, the vasti compensated for moments not generated by the rectus femoris, and gastrocnemius force, the principal contributor to knee contact force in late stance [22], changed only marginally. A comparable bi-articular constraint has been reported for ankle exoskeleton assistance [32]. Substantial knee offloading will therefore require an actuation arrangement that acts across the knee, as in the knee exoskeleton that was predicted to reduce tibiofemoral force by about 9–10% [13].

### Accounting for Interface Load Refines the Recommendation

Comparisons at the optimal solution conceal differences that matter for comfort and usability. Lateral and neutral placements reduced hip contact force similarly at their optima, yet lateral placement required 37% less shear force for a 15% reduction. Comfort is multi-dimensional, depending on pressure, pain, and tissue compression [46], [47], and it is usually assessed only after a prototype exists [48], [49]. Tolerance data nevertheless exist: participants tolerated a mean thigh pulling force of 867 ± 296 N, with individual median limits of about 280–1150 N [23]. That study applied force along the limb and did not measure normal force. All read-offs in this study (300–500 N) lie below the mean limit but above the lowest individual limits. Benefit–force curves, such as those in Fig. 3, therefore allow a placement to be selected for a given force limit before fabrication.

The advantage of lateral placement comes at the cost of interface loading. Because shear force scaled with stiffness, equal-force comparisons were equal-tension comparisons, and at equal tension the lateral path converted force into joint offloading more effectively through its abduction moment (Fig. 4). Routing experiments with a passive back-assist exosuit show that moment-arm orientation alters device-to-body force and perceived comfort [50]. To our knowledge, the effect of the frontal-plane path on the interface load needed for a given hip benefit has not been tested. A lower shear force does not by itself mean a more comfortable interface. The lateral path also produced the highest normal force under min *E*_*L*_ and min *J*_*H*_ , so its benefit depends on an interface that spreads this force over the lateral thigh. Distributing load over several straps lowered model-predicted peak strap forces by 50–60% in a hip exoskeleton [51]. We did not model this distribution, and measuring normal and shear components at the thigh would be the first experimental test of this recommendation.

### Efficient Operating Region Lies Below the Optimal Solution

The cost of the lateral path can be reduced by operating below the optimal solution, because benefit saturates while shear force continues to increase. Under min *J*_*H*_ , lateral placement at *λ* = 0.75 retained 92% of the hip contact force reduction with 83% of the shear force, so the efficient operating region lay below the optimal solution. This matters because effort-based simulations overestimate optimal assistance [31], [32] and experiments set it by sweeping assistance [52]. Lower assistance also reduces gas use in pneumatic devices and electrical energy in motor-driven ones [53]. Experiments that sweep assistance while measuring normal and shear force at the thigh would test whether a lower level also relieves the lateral thigh.

### Comparison with Previous Work

Our predictions are consistent with measured benefits of hip assistance. The comparison between placements across goals and interface load has not, to our knowledge, been reported. The metabolic reductions at the optimal solutions (10.0–12.5%) lie within those measured with a hip-flexion exosuit (7.2% portable; 15.2% tethered [53]). Because effort-based simulations overestimate optimal ankle assistance [32], our predictions are likely upper bounds for the hip as well. Our joint-loading predictions can only be compared against simulation-based studies that report knee loading [9], [13]. To our knowledge, hip contact force has not been measured in hip-exoskeleton studies; the knee reductions we predicted (below 5%) are smaller than those of a knee-spanning exoskeleton device, as noted above [13].

This gap matters for the placement question. Experimental studies of anchor points and frontal-plane torque have reported metabolic or muscle outcomes only, and their conclusions diverge [20], [45]. Our predictions offer one possible explanation: placement had a modest effect on the metabolic reduction (1.2-fold at 400 N) but a large effect on the hip contact force reduction (2.5-fold), so a placement that serves joint loading can appear ineffective when only metabolic cost is measured. Earlier simulation work weighed metabolic benefit against device power under optimal assistance [29]. The present analysis compares placements along the assistance curve and adds interface load as a criterion, which separated placements that were indistinguishable at their optimal solutions. The relative ranking of placements, rather than the absolute magnitude of the predicted benefits, is therefore the result most likely to transfer to device design.

### Limitations and Future Work

This study has several limitations. First, the cohort of five adults without disability, walking at preferred speed, limits generalizability. Second, kinematics were prescribed from unassisted walking and timing was held fixed across assistance levels, so adaptation to assistance was ignored, and the predicted benefits depend on the chosen objective [31]. Third, the actuator was idealized, and the simulated forces (up to 1030 N) exceed what the current PGM hardware delivers at the thigh [17], [18]; only three discrete frontal-plane placements were simulated. Fourth, interface loads were computed from path geometry at the thigh only, not measured; the pelvis interface was not analyzed, and the comfort limits we compared with [23] come from axial pulling in healthy adults, so the normal-force distribution at the lateral thigh and the comfort it implies remain untested. Fifth, the predicted hip and knee contact forces were not validated against instrumented-implant measurements. An experiment that sweeps assistance across placements while measuring metabolic cost, hip loading, and normal and shear force at the thigh would address these points. The study warrants future work. The benefit–load curves suggest that actuator placement should be treated as a design variable to be optimized together with control rather than fixed in advance. Simulations that optimize the path continuously under an explicit interface-load constraint, and predictive simulations that allow gait to adapt to assistance, could identify paths that a comparison of three discrete placements cannot reveal. Garments with adjustable anchor points would allow placement to be matched to each user’s goal. Because the largest predicted differences between placements concerned joint loading, which metabolic measurements alone cannot detect, experimental evaluations of hip exoskeletons would benefit from estimating joint loading alongside metabolic cost. Extending the approach to models of people with hip osteoarthritis or after stroke would test whether goal-specific placement holds when muscle function and gait are altered, in the populations for whom joint offloading matters most.

## V. Conclusion

These simulations indicate that where a soft hip actuator is attached may determine which outcome it serves. Neutral placement favored metabolic cost and lateral placement joint offloading, because the frontal-plane component of the assistive moment determined whether the hip abductors were offloaded or loaded. Placement mattered far more for joint loading than for metabolic cost, and the interface load at which a benefit is delivered, not the optimal solution, separated the placements. For joint offloading, a lateral path with an interface that spreads normal pressure, operated below its optimal solution, is the most promising design, and for metabolic cost, a neutral path. Benefit–force curves may allow this choice to be informed before fabrication, and establishing tolerable cyclic interface loads at the thigh is needed before such curves can guide design.

## VI. Data Availability

The contact force computation and simulation results are available at https://github.com/gunarajulu/Multi-Criteria_Exo, and the participant data are available from the original study upon reasonable request.

## Acknowledgment

This work was supported by JST SPRING, Grant Number JPMJSP2132, and the Promobilia Foundation (ref. 23300). The funders had no role in design, analysis, or writing.

## Notes

https://github.com/gunarajulu/Multi-Criteria_Exo

### Competing Interest Statement

The authors have declared no competing interest.

