## Additional File 1 for "Metabolic and joint-loading benefits of a soft pneumatic hip exoskeleton across actuator placements: a musculoskeletal simulation study": Additional file 1.docx

### Supplementary figures

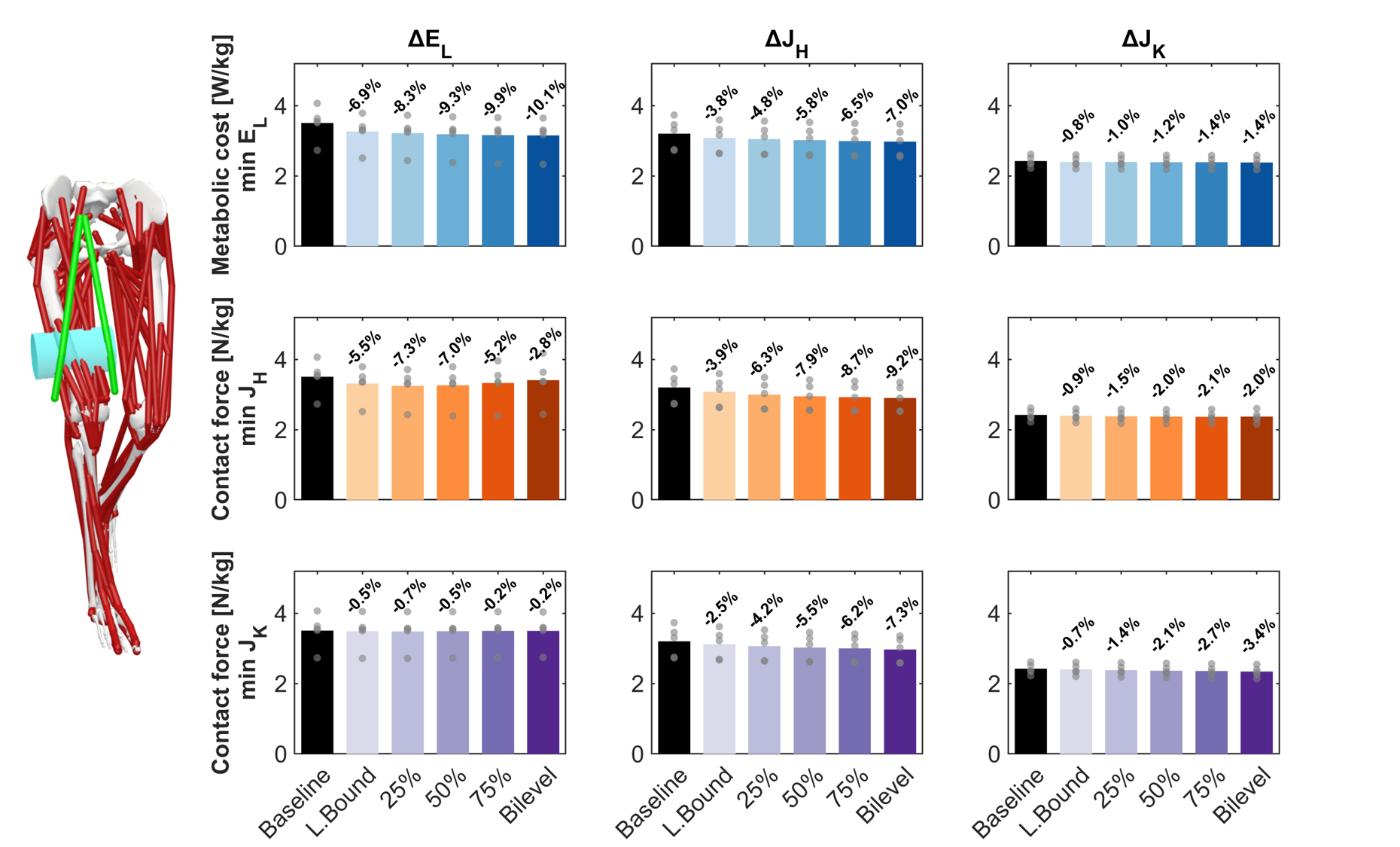

**Fig. S1** Direct and indirect benefits for medial placement at the five assistance levels. Rows correspond to the assistive goal and columns to the outcome (metabolic cost in W/kg; hip and knee contact force in body weights). Black bars show unassisted walking and colored bars the assistance levels from L.Bound ($\lambda$ = 0) to Bilevel ($\lambda$ = 1); percentages give the mean change relative to unassisted walking, and gray dots show individual participants.

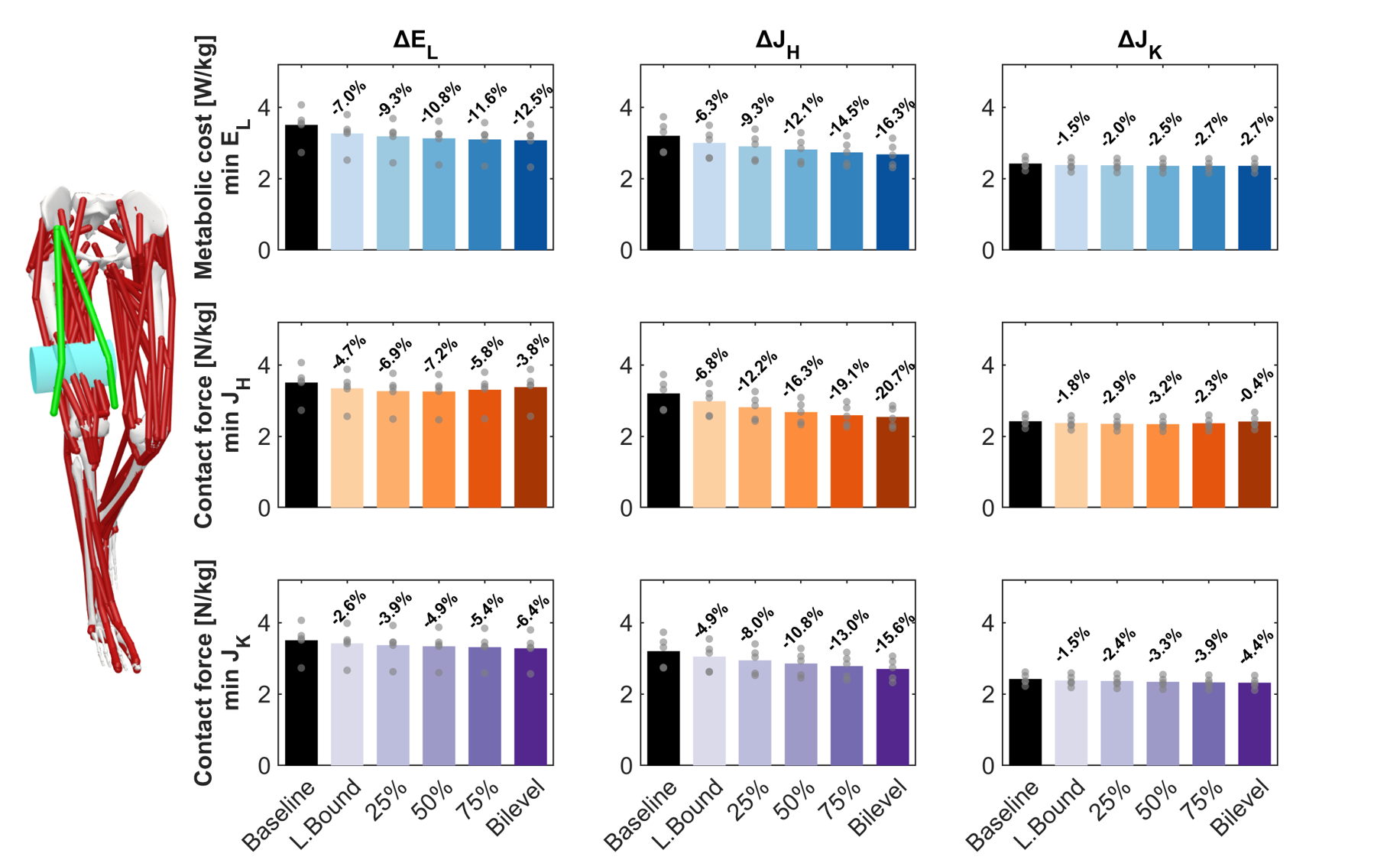

**Fig. S2** Direct and indirect benefits for neutral placement. Layout as in Fig. S1.

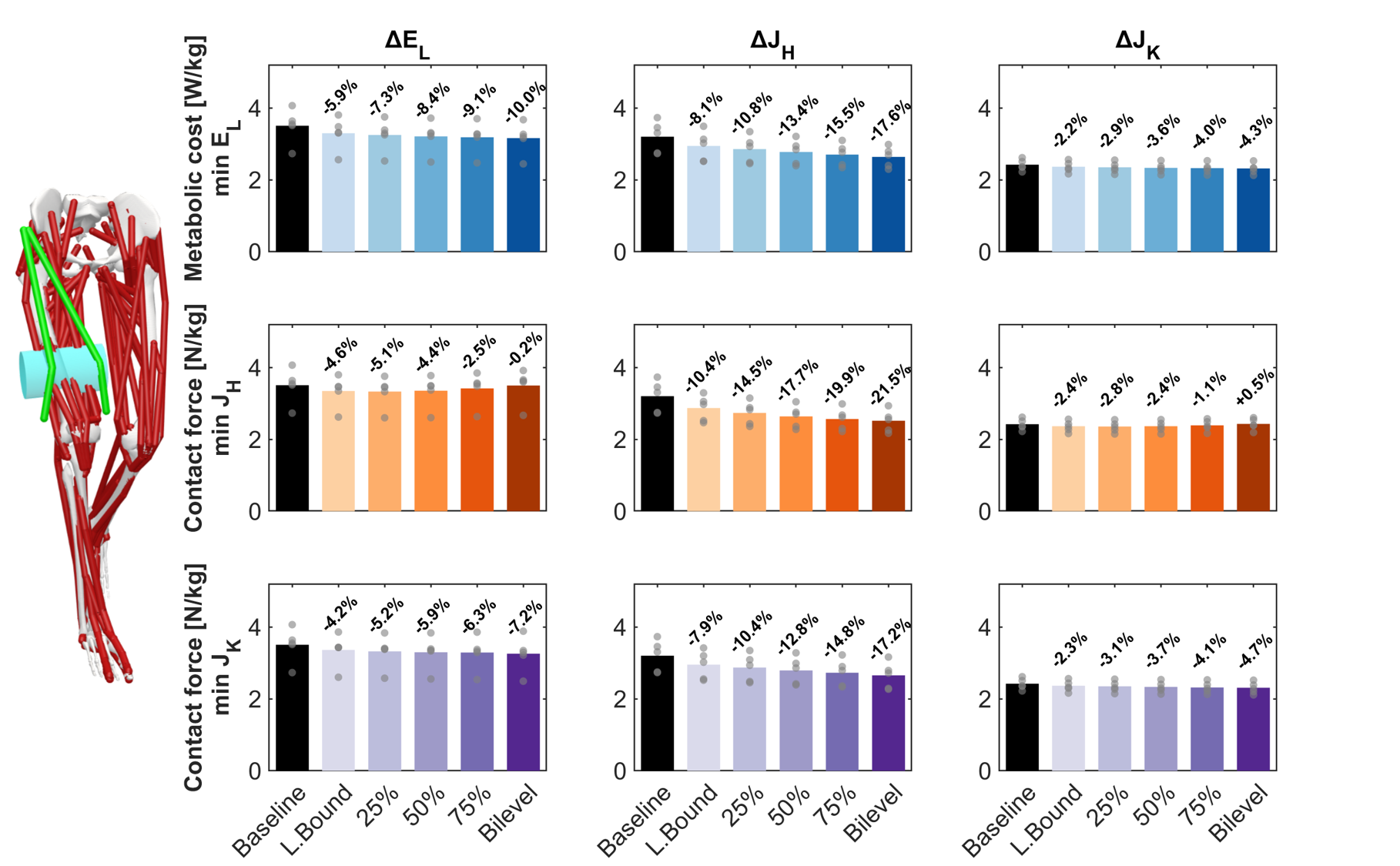

**Fig. S3** Direct and indirect benefits for lateral placement. Layout as in Fig. S1.

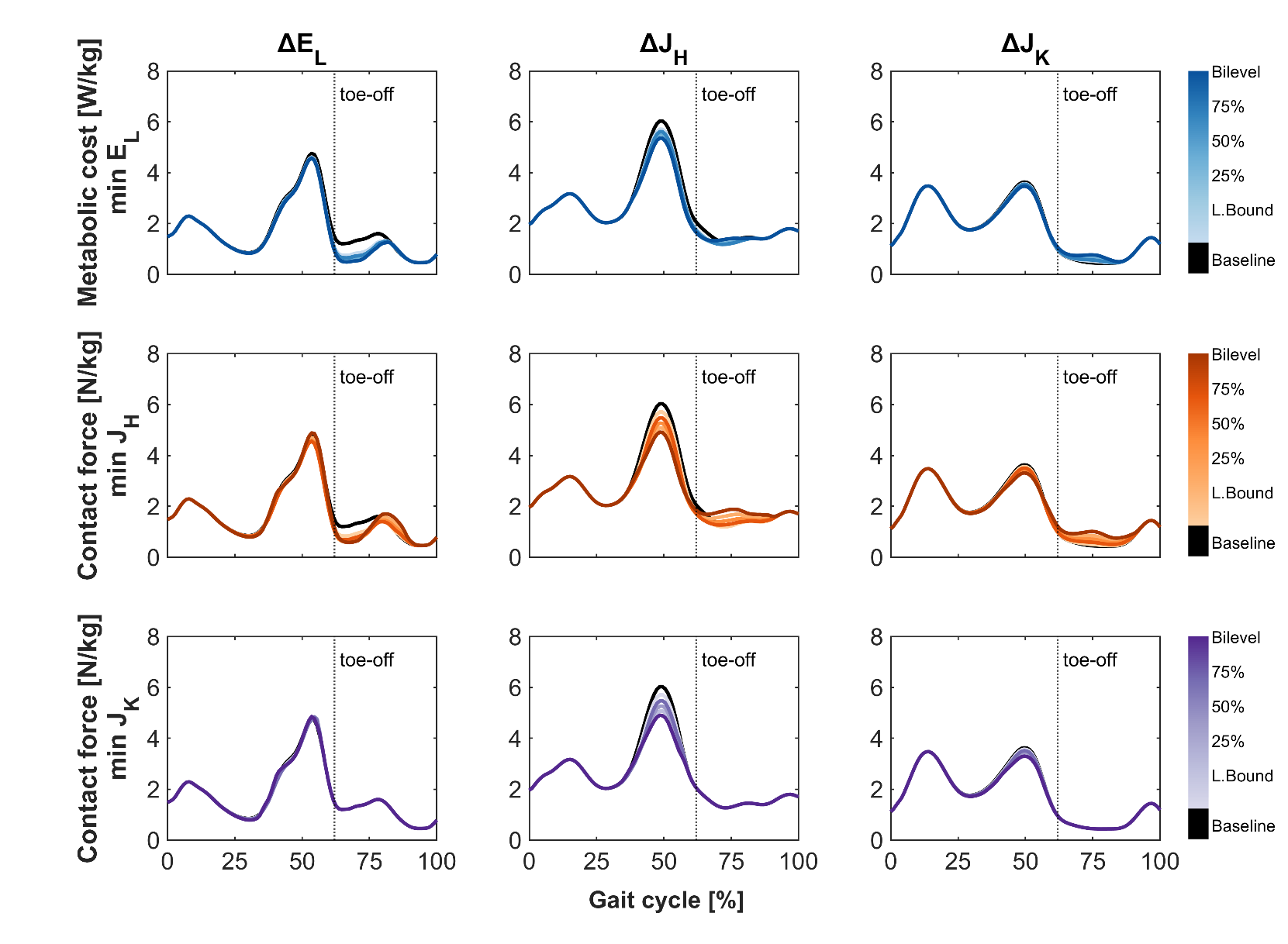

**Fig. S4** Time series of metabolic power and joint contact forces for medial placement. Rows correspond to the assistive goal (min $E_{L}$, min $J_{H}$, min $J_{K}$) and columns to the outcome (metabolic power in W/kg, hip and knee contact force in body weights). Black curves show unassisted walking and colored curves the five assistance levels, from light (L.Bound, $\lambda$ = 0) to dark (Bilevel, $\lambda$ = 1). The dotted line marks toe-off.

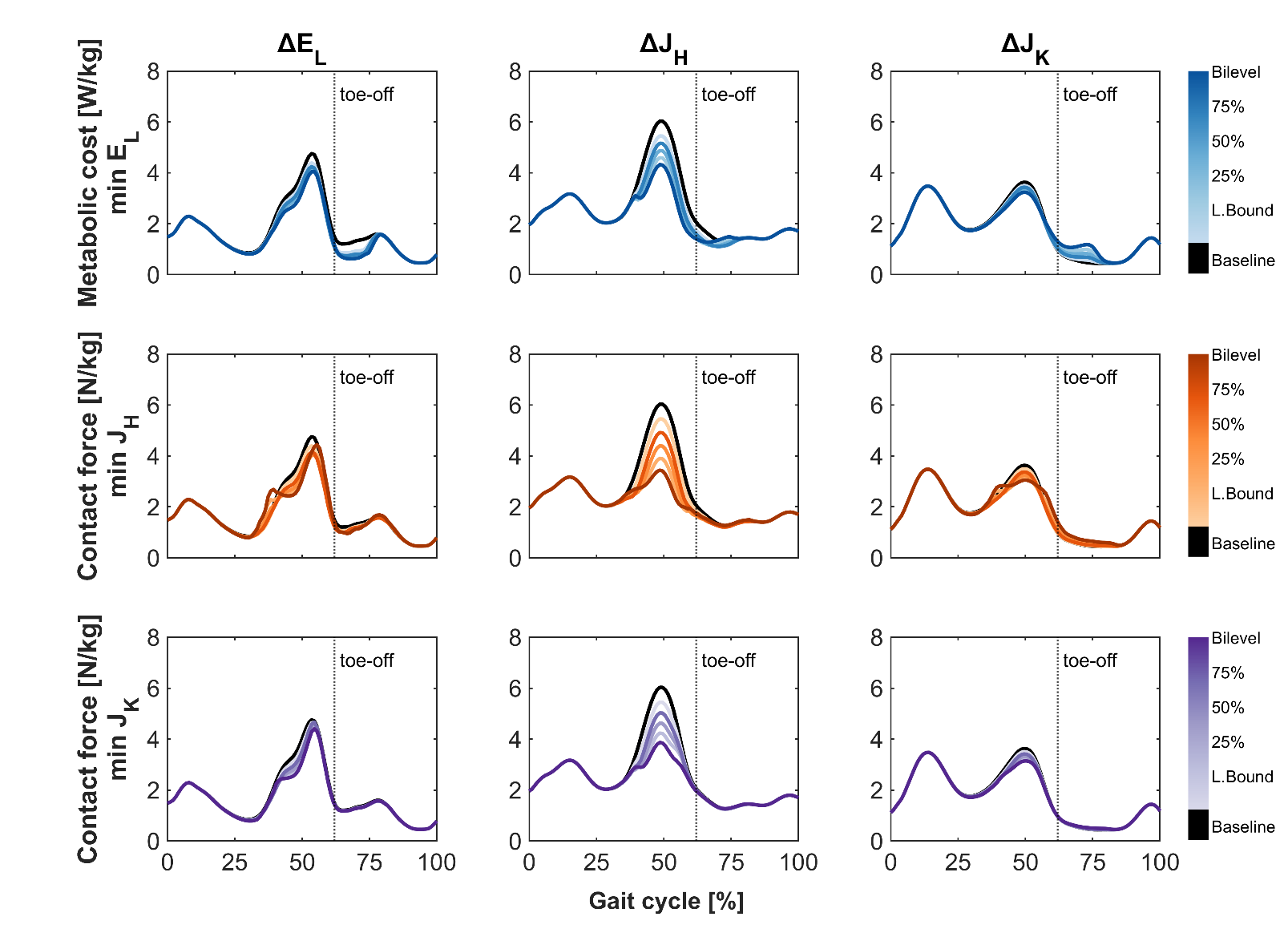

**Fig. S5** Time series of metabolic power and joint contact forces for neutral placement. Layout as in Fig. S4.

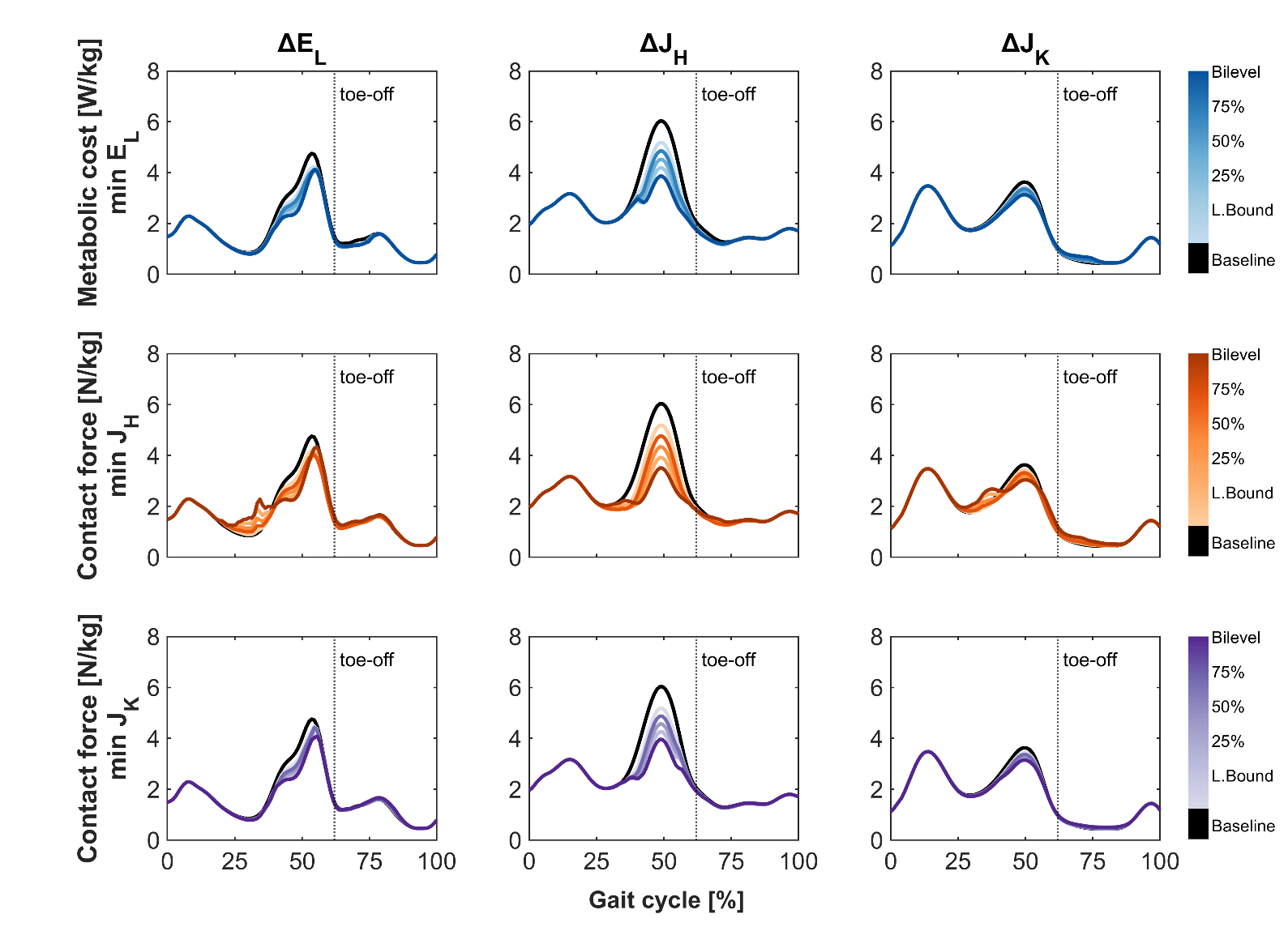

**Fig. S6** Time series of metabolic power and joint contact forces for lateral placement. Layout as in Fig. S4.

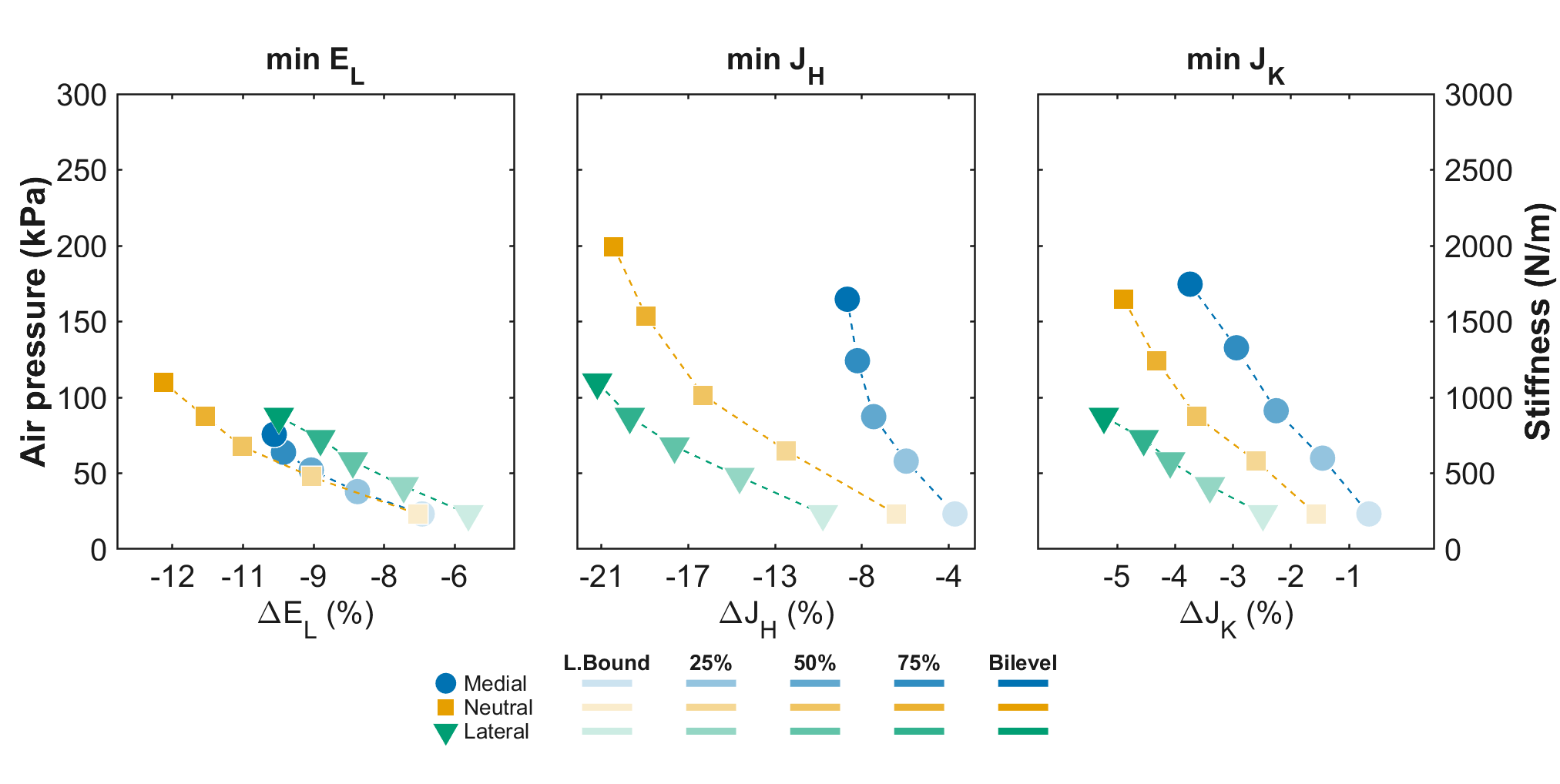

**Fig. S7** Supply pressure and stiffness against direct benefit for each assistive goal and placement across the five assistance levels.

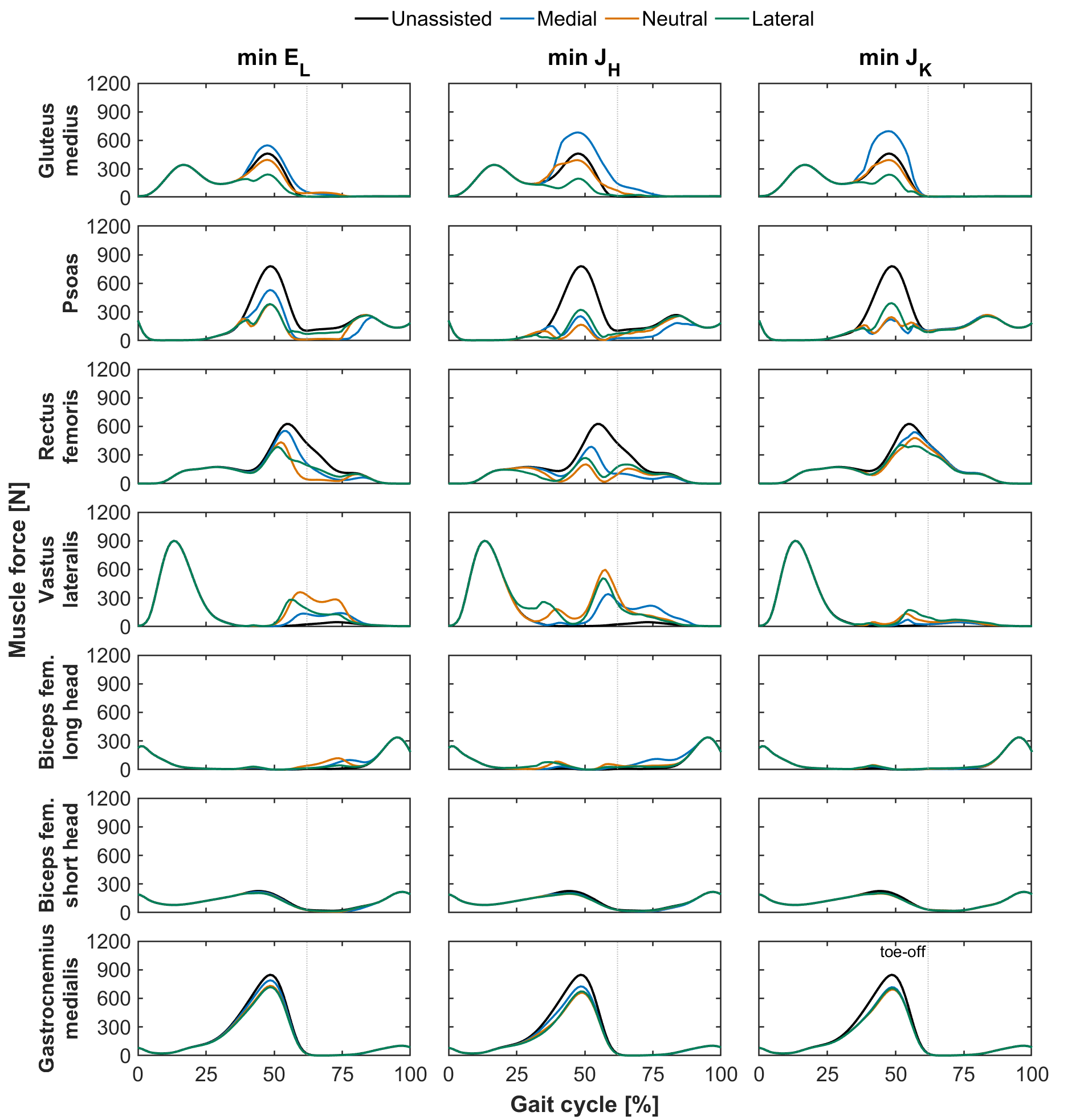

**Fig. S8** Muscle forces at the optimal assistance for each assistive goal (columns): gluteus medius, psoas, rectus femoris, vastus lateralis, biceps femoris long and short heads, and gastrocnemius medialis (rows). Black lines show unassisted walking, and colored lines show assisted walking at medial, neutral, and lateral placements, using the same placement colors as in Figs. 3, 4, and 6. Lines are means across participants; the dotted line marks toe-off.

Muscle activations followed the changes in muscle force: gluteus medius activation increased at medial and decreased at lateral placement, psoas activation decreased at every placement, and rectus femoris activation decreased most under min *J*_H_.

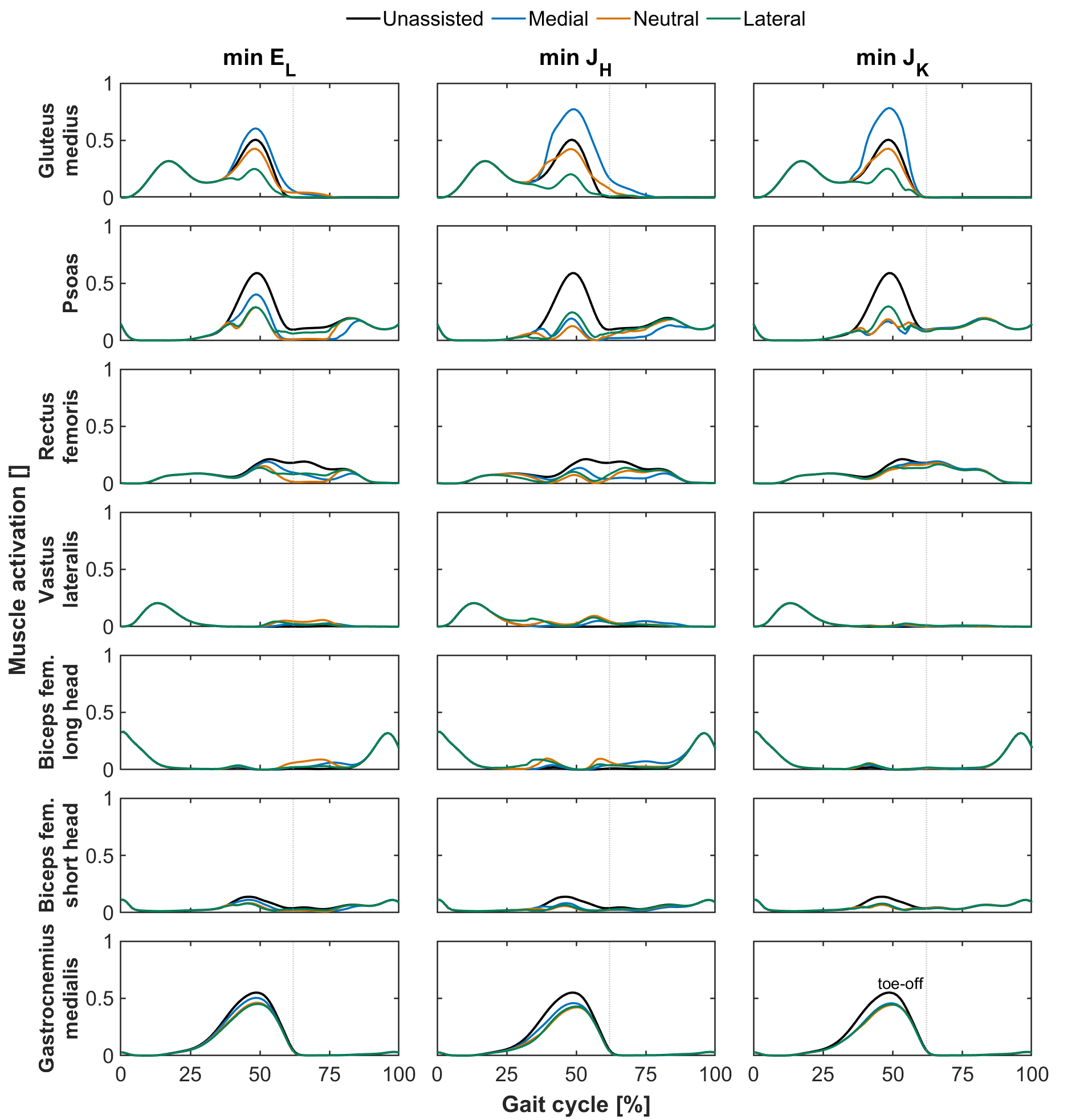

**Fig. S9** Muscle activations at the optimal solution for each assistive goal (columns) and muscle (rows). Black lines show unassisted walking and colored lines assisted walking at medial, neutral, and lateral placement (same colors as in the main figures). Lines are means across participants; the dotted line marks toe-off.

### Solver settings and parameter bounds

**Hardware configurations**

All simulations were performed on a DELL XPS 16 laptop equipped with an Intel® Core™ Ultra 7 155H processor (3.80 GHz, 20 cores), 32 GB RAM, and a 64-bit Windows 11 operating system. GPU acceleration was enabled using an NVIDIA GeForce RTX 4050 Laptop GPU with 6 GB memory. The solver was configured to run in parallel using multithreading and GPU computation where supported.

The bounds of the optimal control parameters were defined from the experimental characterization of the PGM actuator: 500 ≤ $K$ ≤ 3000 N/m, 30 ≤ $T_{s}$ ≤ 70% of the gait cycle, and 5 ≤ $D$ ≤ 50% of the gait cycle, with $T_{s}$ +$D$≤ 100% of the gait cycle. When a candidate violated the last constraint, its duration was shortened so that the actuation window ended within the gait cycle.

### Supplementary tables

**Table S1** Iso-force and iso-benefit read-offs (values of the markers in Fig. 3) from the assistance curves. Top: direct benefit (%) delivered at a prescribed peak interface shear force (300, 400, 500 N). Bottom: peak interface shear force (N) required for a prescribed direct benefit. Values are mean (SD) across participants whose curves reached the prescribed force or benefit; the number of such participants is given in square brackets when less than 5. Values were obtained by fitting a second-order polynomial to each participant's curve. –, benefit not attained by any participant.

| **Goal** | **Read-off** | **Medial** | **Neutral** | **Lateral** |
| --- | --- | --- | --- | --- |
| min $E_{L}$ | Benefit at 300 N [%] | 8.65 (1.59) | 8.73 (1.33) | 7.10 (1.04) |
|  | Benefit at 400 N [%] | 9.81 (2.21) | 10.30 (1.68) | 8.34 (1.14) |
|  | Benefit at 500 N [%] | 10.25 (2.69) | 11.45 (1.99) | 9.21 (1.46) |
| min $J_{H}$ | Benefit at 300 N [%] | 5.16 (0.63) | 9.03 (1.04) | 13.01 (2.03) |
|  | Benefit at 400 N [%] | 6.35 (0.89) | 11.51 (1.30) | 16.07 (2.32) |
|  | Benefit at 500 N [%] | 7.31 (1.13) | 13.69 (1.54) | 18.50 (2.49) |
| min $J_{K}$ | Benefit at 300 N [%] | 1.09 (0.35) | 2.00 (0.66) | 2.98 (0.76) |
|  | Benefit at 400 N [%] | 1.47 (0.46) | 2.59 (0.86) | 3.69 (0.96) |
|  | Benefit at 500 N [%] | 1.85 (0.56) | 3.11 (1.02) | 4.24 (1.10) |
| min $E_{L}$ | Force for 8% [N] | 268 (33) **[3/5]** | 298 (94) **[4/5]** | 349 (71) **[4/5]** |
|  | Force for 10% [N] | 349 (79) **[3/5]** | 349 (53) **[4/5]** | 505 (94) **[3/5]** |
| min $J_{H}$ | Force for 12% [N] | 873 **[1/5]** | 430 (72) | 279 (67) |
|  | Force for 15% [N] | – **[0/5]** | 592 (131) | 375 (94) |
|  | Force for 20% [N] | – **[0/5]** | 815 (101) **[2/5]** | 527 (48) **[4/5]** |
| min $J_{K}$ | Force for 3% [N] | 677 (17) **[3/5]** | 439 (132) **[4/5]** | 343 (152) |
|  | Force for 4% [N] | 922 (2) **[2/5]** | 532 (4) **[3/5]** | 360 (26) **[3/5]** |

**Table S2.** Second-order polynomial regression coefficients and goodness-of-fit statistics for group-mean relationships between peak interface shear force and outcome reduction. For each placement, assistance goals, and outcome, a quadratic regression was fitted to the five participant mean data points corresponding to the five assistance levels. The fitted model was $B=\beta_{2}C_{H}^{2}+\beta_{1}C_{H}+ \beta_{0}$, where $B$denotes outcome reduction and $C_{H}$denotes peak interface shear force (N). The table reports the regression coefficients, coefficient of determination ($R^{2}$), and number of data points used for each fit ($n=5$).

| **Objective** | **Placement** | **Outcome** | $\boldsymbol{\beta}_{\boldsymbol{2}}$ | $\boldsymbol{\beta}_{\boldsymbol{1}}$ | $\boldsymbol{\beta}_{\boldsymbol{0}}$ | $\boldsymbol{R}^{\boldsymbol{2}}$ | $\boldsymbol{n}$ |
| --- | --- | --- | --- | --- | --- | --- | --- |
| min $E_{L}$ | Medial | ${\Delta E}_{L}$ | -4.41E-05 | 4.33E-02 | -2.83E-01 | 1.00E+00 | 5 |
|  | Neutral | ${\Delta E}_{L}$ | -2.13E-05 | 3.09E-02 | 1.39E+00 | 9.97E-01 | 5 |
|  | Lateral | ${\Delta E}_{L}$ | -1.46E-05 | 2.34E-02 | 1.45E+00 | 9.97E-01 | 5 |
|  | Medial | $\Delta J_{H}$ | -2.02E-05 | 2.61E-02 | -8.68E-01 | 1.00E+00 | 5 |
|  | Neutral | $\Delta J_{H}$ | -1.74E-05 | 3.79E-02 | -1.17E+00 | 1.00E+00 | 5 |
|  | Lateral | $\Delta J_{H}$ | -1.78E-05 | 4.13E-02 | -2.45E-01 | 1.00E+00 | 5 |
|  | Medial | $\Delta J_{K}$ | -5.91E-06 | 6.69E-03 | -3.98E-01 | 9.95E-01 | 5 |
|  | Neutral | $\Delta J_{K}$ | -8.30E-06 | 9.97E-03 | -2.98E-01 | 9.98E-01 | 5 |
|  | Lateral | $\Delta J_{K}$ | -1.17E-05 | 1.55E-02 | -7.17E-01 | 1.00E+00 | 5 |
| min $J_{H}$ | Medial | ${\Delta E}_{L}$ | -2.47E-05 | 2.32E-02 | 1.94E+00 | 9.82E-01 | 5 |
|  | Neutral | ${\Delta E}_{L}$ | -1.80E-05 | 2.11E-02 | 1.15E+00 | 9.84E-01 | 5 |
|  | Lateral | ${\Delta E}_{L}$ | -3.73E-05 | 2.36E-02 | 1.16E+00 | 9.95E-01 | 5 |
|  | Medial | $\Delta J_{H}$ | -1.14E-05 | 2.01E-02 | 1.73E-01 | 9.97E-01 | 5 |
|  | Neutral | $\Delta J_{H}$ | -1.51E-05 | 3.56E-02 | -2.96E-01 | 1.00E+00 | 5 |
|  | Lateral | $\Delta J_{H}$ | -3.20E-05 | 5.31E-02 | -4.42E-02 | 1.00E+00 | 5 |
|  | Medial | $\Delta J_{K}$ | -4.74E-06 | 6.88E-03 | -4.04E-01 | 9.98E-01 | 5 |
|  | Neutral | $\Delta J_{K}$ | -1.24E-05 | 1.38E-02 | -6.43E-01 | 9.99E-01 | 5 |
|  | Lateral | $\Delta J_{K}$ | -2.67E-05 | 1.76E-02 | -2.14E-01 | 9.96E-01 | 5 |
| min $J_{K}$ | Medial | ${\Delta E}_{L}$ | -1.18E-06 | 5.77E-04 | 5.20E-01 | 8.20E-01 | 5 |
|  | Neutral | ${\Delta E}_{L}$ | -3.18E-06 | 9.15E-03 | 7.93E-01 | 9.92E-01 | 5 |
|  | Lateral | ${\Delta E}_{L}$ | -1.76E-06 | 1.03E-02 | 2.08E+00 | 9.88E-01 | 5 |
|  | Medial | $\Delta J_{H}$ | -3.69E-06 | 1.06E-02 | 4.66E-01 | 9.94E-01 | 5 |
|  | Neutral | $\Delta J_{H}$ | -4.69E-06z | 2.13E-02 | 4.51E-01 | 9.99E-01 | 5 |
|  | Lateral | $\Delta J_{H}$ | -6.21E-06 | 3.18E-02 | 1.04E+00 | 9.99E-01 | 5 |
|  | Medial | $\Delta J_{K}$ | -4.18E-07 | 4.20E-03 | -1.31E-01 | 1.00E+00 | 5 |
|  | Neutral | $\Delta J_{K}$ | -3.37E-06 | 8.29E-03 | -1.91E-01 | 1.00E+00 | 5 |
|  | Lateral | $\Delta J_{K}$ | -4.72E-06 | 1.05E-02 | 2.34E-01 | 9.98E-01 | 5 |

**Table S3** Benefit-to-burden ratio $\eta$ (percentage points of direct benefit per 100 N of peak interface shear force) at each assistance level, as plotted in Fig. 6. Values are means (SD) across five participants.

| **Goal** | **Placement** | $\boldsymbol{\lambda}$ **= 0** | **0.25** | **0.5** | **0.75** | **1** |
| --- | --- | --- | --- | --- | --- | --- |
| min $E_{L}$ | Medial | 3.26 (0.51) | 2.98 (0.48) | 2.69 (0.43) | 2.39 (0.38) | 2.11 (0.32) |
|  | Neutral | 3.24 (0.48) | 2.85 (0.43) | 2.49 (0.39) | 2.15 (0.34) | 1.92 (0.30) |
|  | Lateral | 2.63 (0.45) | 2.40 (0.35) | 2.18 (0.29) | 1.95 (0.25) | 1.83 (0.24) |
| min $J_{H}$ | Medial | 1.82 (0.18) | 1.65 (0.20) | 1.42 (0.18) | 1.20 (0.15) | 1.04 (0.12) |
|  | Neutral | 3.10 (0.37) | 2.85 (0.33) | 2.57 (0.27) | 2.27 (0.22) | 1.97 (0.17) |
|  | Lateral | 4.57 (0.77) | 4.23 (0.66) | 3.87 (0.54) | 3.48 (0.44) | 3.14 (0.37) |
| min $J_{K}$ | Medial | 0.35 (0.11) | 0.37 (0.12) | 0.37 (0.11) | 0.36 (0.10) | 0.36 (0.09) |
|  | Neutral | 0.67 (0.22) | 0.65 (0.21) | 0.62 (0.20) | 0.57 (0.18) | 0.52 (0.15) |
|  | Lateral | 1.04 (0.27) | 1.00 (0.26) | 0.94 (0.26) | 0.88 (0.25) | 0.84 (0.24) |
